# DynamicsNet: A generalizable neural network for estimating human motion dynamics from kinematics across daily and athletic activities

**DOI:** 10.64898/2026.12.05.771653

**Authors:** Janelle M. Kaneda, Scott D. Uhlrich, Nicholas A. Bianco, Tian Tan, Scott L. Delp, Jennifer L. Hicks

## Abstract

**Objective:** Quantifying the forces driving human motion outside of laboratory settings would advance the field of biomechanics. Markerless motion capture systems can measure kinematics outside of a laboratory, but current out-of-lab dynamics methods are limited to computationally-expensive musculoskeletal simulations or machine learning models trained for single activities. Thus, our goal was to train a machine learning model to estimate movement dynamics from kinematics across diverse tasks.

**Methods:** We developed DynamicsNet, a spatiotemporal graph convolutional network that uses kinematic features to predict ground reaction forces (GRFs), centers of pressure, and ground reaction moments. We trained and evaluated DynamicsNet with optical motion capture and force plate data from 168 individuals performing various activities, including walking, running, jumping, and squatting.

**Results:** DynamicsNet had mean absolute errors of 2.9 percent bodyweights for GRFs and 2.2 cm for centers of pressure, averaged across multiple activity types from held-out data. In leave-one-activity-out cross validation, vertical GRF mean absolute errors for held-out activities ranged from 2.8-6.2 percent bodyweights. In a series of case studies analyzing squats, jumps, gait modifications, and balance, DynamicsNet captured meaningful differences in dynamics-based metrics, even on unseen data. For example, DynamicsNet detected knee flexion moment asymmetries during squats from video-derived kinematics with 90% accuracy, outperforming musculoskeletal simulation while being 300 times faster.

**Conclusion:** DynamicsNet estimates human motion dynamics on diverse activity types within and outside of its training data, outperforming previous methods.

**Significance:** DynamicsNet could enable rapid out-of-lab screening and rehabilitation monitoring for diverse motions. Our trained models, code, and datasets are publicly shared.

## I. Introduction

**H**UMAN motion dynamics describe the forces acting on the body, including ground reaction forces (GRFs), centers of pressure, and joint moments. Measuring dynamics across different motion types is critical for assessing movement health and ability. For example, calculating inter-limb loading asymmetries after surgery for anterior cruciate ligament tears can inform readiness for return to play [1]; estimating knee joint loading during gait can help track knee osteoarthritis progression [2]; and measuring center of pressure trajectories during postural sway can help monitor fall risk [3]. Despite the millions of individuals living with movement limitations who may benefit from assessment of their movement dynamics, it is not feasible to measure dynamics at scale, since traditional assessments require expensive cameras and force plates and can take multiple days for data collection and processing.

Utilizing physics-based simulation to estimate human motion dynamics from observed kinematics can eliminate dependency on force plates. For example, using trajectory optimization with musculoskeletal models produces dynamically-consistent GRFs and centers of pressure [4]–[7]. Although physics is generalizable to different motion types (Table I), the use of simulations is hindered by the need for extensive, task-specific parameter tuning along with high computational costs (e.g., several hours to simulate a trial that is only a few seconds long). And simulations can still have errors up to 26% of bodyweight for dynamic tasks like jumps [8]. The recent physics-based optimization framework OpenGRF is faster than trajectory optimization (two minutes for one second of motion), but has challenges with capturing centers of pressure and mediolateral GRF [9]. Even simpler physics-based methods use Newton’s second law to estimate total GRFs from kinematically-derived, whole-body center of mass acceleration [10], [11]. However, errors can reach 19% of bodyweight for tasks like running [10]. This approach is also unable to resolve bilateral GRFs during the double-support phase, thus requiring further analytical formulations [12].

**TABLE 1.** Previous methods for estimating vertical ground reaction force.

| **Activity** | **Study** | **Error (%BW)** | **Method** | **Input** |
|---|---|---|---|---|
| Walk | [13] | ∼3.9 (RMSE) | ML | Marker-based Mocap |
| Balance | [14] | 6.3 (MAE) | Physics | Marker-based Mocap |
| Run | [15] | 11.0 (RMSE) | ML | Marker-based Mocap |
| Jump | [16] | ∼7.0 (RMSE) | Physics | Marker-based Mocap |
| Squats | [17] | 6.2 (RMSE) | Physics | IMU |
| Lunge | [17] | 5.7 (RMSE) | Physics | IMU |
| Stairs | [18] | 3.7 (RMSE) | ML | Marker-based Mocap |

Root mean square error (RMSE) or mean absolute error (MAE) for vertical ground reaction force in percent bodyweights (%BW). ML: machine learning; Physics: physics-based simulation or analytical physics-based methods; Marker-based Mocap: optical motion capture; IMU: inertial measurement unit.

Machine learning models have emerged as a faster and potentially more accurate alternative to physics-based methods for resolving bilateral GRFs [19] and estimating dynamics overall [20], [21]. Since collecting large datasets in motion capture laboratories is challenging, machine learning models have primarily been trained to estimate GRFs for a single activity, such as walking [13], running [15], [22], stair climbing [18], reaching tasks [23], or cutting [24]. While these models have performed well for the individual activities they were trained on (Table I), a model that can rapidly and accurately estimate dynamics across multiple activity types would have broader impact.

A few machine learning models have been trained and evaluated on multiple activities, including running, squats, jumps, and sports maneuvers [25]–[27]. In addition to having errors of 9–47% of bodyweight [25], [26], their training and test datasets were small (at most eight participants), which could limit the models’ generalizability to new participants. GaitDynamics, the recent generative diffusion model trained on a large dataset of multiple activities [28], has achieved state-of-the-art performance for gait [20]. Another recent foundation model, PathoGaitFM, has enabled dynamics estimation in diverse clinical populations [29]. However, there is a need to evaluate dynamics estimation for activities beyond walking and running.

Incorporating physics-based methods into machine learning could improve performance on unseen activities and increase generalizability [30], [31]. For example, deriving physics-based features from kinematics, such as the whole-body center of mass acceleration, can help predict total GRF trajectories [10]. Previous work has also shown that graph convolutional networks based on the human skeleton can classify activities based on kinematic trajectories, outperforming recurrent and convolutional networks that omit the kinematic chain of the body [32], [33]. Graph-based approaches could be useful for estimating dynamics, and have been used to estimate GRF [34], [35], joint moments [34], or centers of pressure [36], but there is not yet a single model that estimates full external load information (GRF, centers of pressure, and ground reaction moments) across multiple activities.

In this work, we present DynamicsNet, a graph convolutional network that uses kinematic trajectories (i.e., joint angles, joint center positions, and feet and pelvis body kinematics) along with physics-based input features to estimate full external load information for daily and athletic activities. DynamicsNet was trained on a subset of the AddBiomechanics Dataset [28], a large, high-quality, and harmonized dataset of 15 biomechanical studies with optical motion capture and force plate measurements from 168 participants performing gait and over eight other motion types. To evaluate DynamicsNet’s generalizability, we tested the model on different motion types within its training distribution on a held-out test set, and outside its training distribution through leave-one-activity-out cross validation. We also evaluated the model in the context of three clinically relevant case studies:

1. detecting loading asymmetries during squats and drop jump landings using held-out OpenCap smartphone video-based kinematics data [6];
2. estimating GRF and knee adduction moment, a key metric associated with knee osteoarthritis progression [2] and severity [37], using held-out data of natural and modified walking from individuals with knee replacements [38], [39];
3. and an exploratory evaluation of balance assessment, with data from postural sway trials [40] to capture differences in center of pressure trajectories.

To enable DynamicsNet’s use in future studies and model fine-tuning for other applications, we have shared our data, code, trained models, and example evaluation pipelines at: https://janellekaneda.github.io/DynamicsNet-project-page/.

## II. Methods

### A. Dataset Processing

To train and evaluate DynamicsNet, we used the AddBiomechanics Dataset, which in its entirety contains standardized optical motion capture and force plate data at 100 Hz from over nine different activity types, 15 studies, and 270 participants [28]. We used the scaled OpenSim skeletal models without arms [42], [43], and the inverse kinematics results calculated without force plate data optimization [41] to avoid data leakage.

We used a subset of the full dataset, excluding the OpenCap validation [6] and knee “Grand Challenge” [38], [39] datasets for completely held-out evaluation in our case studies. We also manually reviewed the data to eliminate trials with erroneous force plate measurements or inverse kinematics results. Further details about cleaning criteria, manual reviews, and activity type classification are described in Supplementary Note 1. The final curated dataset of 168 participants is available at DynamicsNet’s project page. We randomly split this curated dataset 80:10:10 by participant into training, development, and test sets, ensuring that all activities were represented in each split (Table II).

**TABLE 2.** Participant Demographics and Activity Distribution Across the Refined AddBiomechanics Dataset Splits.

|  | **Training (∼80%,** *n* = 134) |  |  | **Development (∼10%,** *n* = 17) |  |  | **Test (∼10%,** *n* = 17) |  |  |
|---|---|---|---|---|---|---|---|---|---|
| Sex (M/F/unknown) | 84 / 42 / 8 |  |  | 11 / 5 / 1 |  |  | 11 / 5 / 1 |  |  |
| Height (m) | 1.71 ± 0.10 |  |  | 1.71 ± 0.11 |  |  | 1.72 ± 0.10 |  |  |
| Body mass (kg) | 68.72 ± 13.12 |  |  | 69.66 ± 11.65 |  |  | 69.03 ± 7.35 |  |  |
| **Activity** | **Trials** | **Time (min)** | **% of set** | **Trials** | **Time (min)** | **% of set** | **Trials** | **Time (min)** | **% of set** |
| Walk | 4148 | 902.6 | 68.9 | 334 | 75.7 | 57.1 | 516 | 114.7 | 66.9 |
| Balance | 724 | 236.3 | 18.0 | 90 | 30.0 | 22.6 | 92 | 30.3 | 17.7 |
| Run | 746 | 126.7 | 9.7 | 122 | 21.0 | 15.8 | 123 | 21.1 | 12.3 |
| Jump | 73 | 13.8 | 1.1 | 9 | 1.6 | 1.2 | 9 | 1.5 | 0.9 |
| Squat | 68 | 9.6 | 0.7 | 7 | 1.0 | 0.8 | 9 | 1.2 | 0.7 |
| Lunge | 23 | 6.7 | 0.5 | 4 | 1.0 | 0.8 | 4 | 1.1 | 0.6 |
| Stairs | 97 | 3.0 | 0.2 | 11 | 0.3 | 0.3 | 10 | 0.3 | 0.2 |
| Sit-to-stand | 43 | 2.6 | 0.2 | 5 | 0.2 | 0.2 | 6 | 0.3 | 0.2 |
| Other | 47 | 9.5 | 0.7 | 9 | 1.7 | 1.3 | 7 | 1.1 | 0.7 |
| **Total** | **5969** | **1310.9** | **100** | **591** | **132.6** | **100** | **776** | **171.6** | **100** |

Height and body mass are reported as mean ± standard deviation. The number of trials includes separate trial segments due to the processing method in AddBiomechanics [28], [41]. Percentages are calculated as the proportion of total time within the dataset split. The sets were split by individual so that there were no overlapping individuals or trials in each set. M: male; F: female.

### B. DynamicsNet Features

#### Input Features

DynamicsNet uses a combination of joint and body segment kinematics along with physics-based, whole-body features derived from kinematics as input features (Fig. 1; Supplementary Table I). We used joint angles from the AddBiomechanics Dataset for the lumbar joint and lower limbs. We used OpenSim 4.5 [43] and each participant’s scaled skeletal model to compute the rest of the input features, including three-dimensional joint center trajectories, the angular and linear velocities and accelerations of the pelvis body, the position and velocity of the calcaneus and toe bodies, and the physics-based features described below.

**Fig 1.**
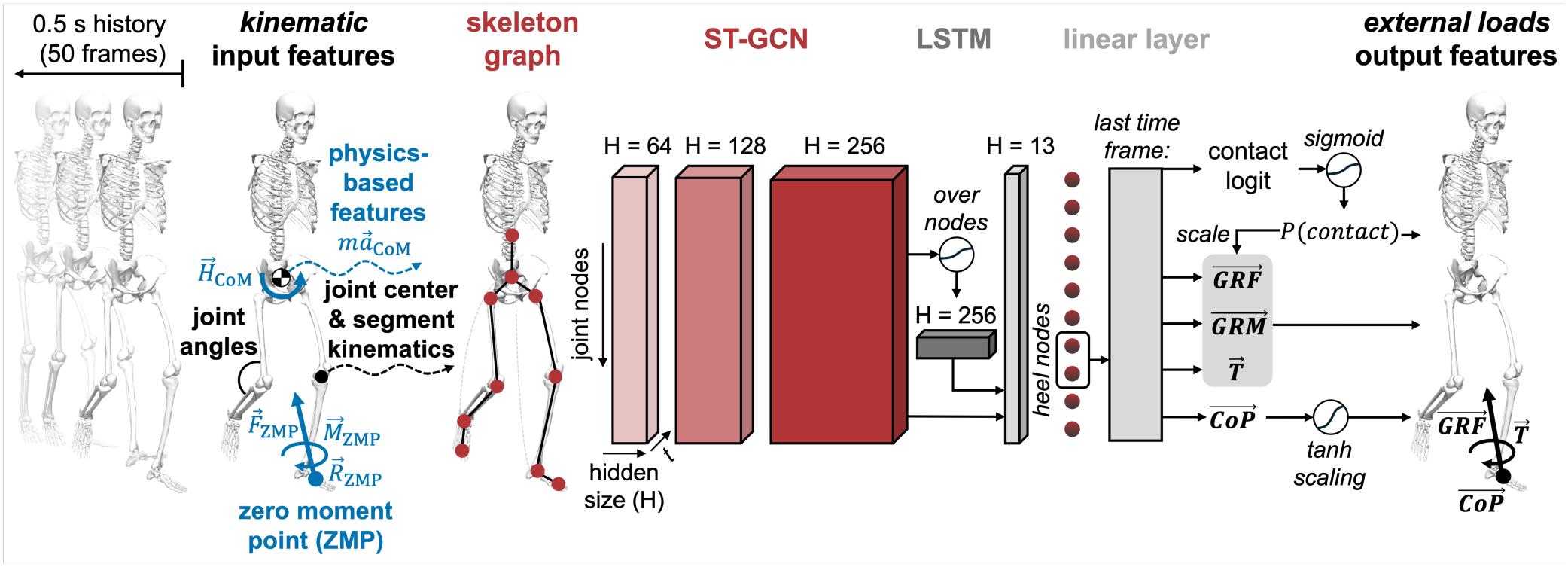
**Overview of DynamicsNet**, which uses a 0.5 s window of joint and body segment kinematics along with physics-based features, including whole-body center of mass acceleration (**a**_**CoM**_), whole-body angular momentum (**H**_**CoM**_), and those derived from the zero moment point (ZMP) to predict three-dimensional ground reaction force (GRF), ground reaction moment (GRM), free torque (T), center of pressure (CoP), and ground-contact classification for each foot at the last frame of the window. Vector-based inputs and outputs are expressed in the pelvis reference frame, except for CoP, which is expressed in the calcaneus reference frame. DynamicsNet consists of spatiotemporal graph convolutional network (ST-GCN) layers [32], [33], with the spatiotemporal graph defined as the kinematic chain between the lumbar and lower limb joints. A long-short term memory (LSTM) module adds global temporal learning over all of the graph nodes. Finally, a linear layer maps the concatenated ST-GCN and LSTM embeddings to the output features. Predicted contact classification scales the GRF, GRM, and T outputs, and CoP is passed through a hyperbolic tangent activation to constrain the model’s predictions to be within the feet regions.

We estimated the net GRF as *m***a**_CoM_, where *m* is the participant’s mass and **a**_CoM_ is the whole-body center of mass (CoM) acceleration, calculated from the participant’s skeletal model and the joint angles and pelvis translation computed from inverse kinematics. We also computed whole-body angular momentum with OpenSim as the sum of each skeletal model segment’s angular momentum about the whole-body CoM. We used this feature as a proxy for ground reaction moments, since the moment acting on the CoM is equal to the change in whole-body angular momentum.

To help inform center of pressure (CoP) estimates, we used input features derived from the zero moment point (ZMP), which is the point on the ground plane where the net moments about the horizontal axes are zero. ZMP has been widely used for dynamic stability conditions in robotics [44] and estimating external loads in biomechanics [45], [46]. We calculated the ZMP location (**r**_ZMP_) along with the residual loads at the ZMP (**F**_ZMP_, **M**_ZMP_) from inverse dynamics without external load information, using the method from [47]. We masked **F**_ZMP_, **M**_ZMP_, and **r**_ZMP_ with zeros when **F**_ZMP_ was less than 10 N to remove large spikes during flight phase when the ZMP is undefined.

#### Output Features

DynamicsNet predicts all metrics measured by force plates, including three-dimensional GRF, CoP, and the vertical free torque at the foot (T) (Fig. 1). DynamicsNet also estimates the three-dimensional ground reaction moment (GRM). We calculated GRM measurements from the force plate data (1):

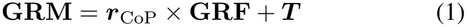

where ***r***_CoP_ is the center of pressure vector calculated from the world frame origin.

DynamicsNet also predicts whether each foot is in contact with the ground or not, using the ground-contact classification labels from the AddBiomechanics Dataset for training. For the model’s final predictions, we applied the predicted contact classification mask for each foot to **GRF, GRM, *T***, and ***r***_CoP_.

#### Reference Frame and Scaling of Features

To remove dependence on global orientation and to account for varying movement directions across the different studies in the AddBiomechanics Dataset, we expressed all vector-based input and output features in the pelvis reference frame, except for centers of pressure, which we expressed in the calcaneus body reference frame for each limb. We scaled **F**_ZMP_, **M**_ZMP_, **GRF, *T***, and **GRM** by body mass. Additional details for computing DynamicsNet features can be found in Supplementary Note 2.

### C. DynamicsNet Model Architecture

DynamicsNet uses a 0.5 s history window to predict all external load outputs for the last frame of the window (Fig. 1). The core architecture of DynamicsNet is a spatiotemporal graph convolutional network (ST-GCN) [32], [33]. We used an undirected graph with the nodes as the torso and lower limb joint centers and spatial edges as the body segments between joint nodes, based on the kinematic chain of the human skeleton. We also used adaptive edge weights that allowed the model to tune the strength of existing connections, as well as learn additional connections between joint nodes [33].

We input the kinematic features into their corresponding joint node (e.g., knee flexion angles and knee joint center trajectories into the knee joint nodes). We input all physics-based features to the pelvis joint node, except for **r**_ZMP_, which was input into each metatarsophalangeal joint node (Supplementary Table I). In the skeleton graph, we added a “skip” connection between the pelvis and ankle joint nodes to allow the physics-based feature information to more directly inform the model predictions (Fig. 1). For each joint node, we used a small feedforward network to project the features to a standard size of 64 channels. Then, we input these standardized feature embeddings into the first ST-GCN layer.

In total, we used three stacked ST-GCN layers with hidden sizes of 64, 128, and 256 [32].

To incorporate more global learning over the full skeleton and motion history in addition to the local relationships captured by the ST-GCN, we added a unidirectional long short-term memory (LSTM) unit with hidden size of 256 after the ST-GCN layers [48]–[50] (Supplementary Note 3). We input the concatenated LSTM and last-layer ST-GCN embeddings into the final linear layer with output size of 13, corresponding to the number of output features for each foot: three-dimensional GRF, CoP, T, and GRM, and a contact classification logit. We retained the last time frame of the linear layer outputs for subsequent predictions.

For each foot, we extracted the output features from the calcaneus joint node. We applied a sigmoid activation to the contact classification logit to obtain a contact probability. To improve predictions of zero force when there was no foot-ground contact, we scaled GRF, T, and GRM by the contact probability for each foot. We also constrained CoP predictions to be within a rectangular region around the feet using a hyperbolic tangent activation (Supplementary Note 3).

The final DynamicsNet predictions for each foot were the three-dimensional GRF, T, and GRM expressed in the pelvis reference frame; the three-dimensional CoP expressed in the calcaneus reference frame; and the contact probability, with values greater than 0.5 indicating foot-ground contact.

### D. Model Training

Programming libraries and hardware information for dataset processing, model training, and evaluation can be found in Supplementary Note 4.

#### Constructing Training Samples

We evaluated sliding windows of 50 frames for each trial, with a stride of one frame, resulting in 6,828,863 valid training samples. To account for the activity imbalance in the training dataset, we used inverse-frequency weights *w*_*a*_ for each training sample’s activity type *a* (2):

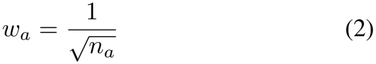

where *n*_*a*_ is the total number of valid training samples for activity type *a*. Training samples were randomly sampled with replacement using probabilities proportional to these weights.

#### Loss Function

The loss function consisted of weighted error terms for each of DynamicsNet’s outputs (3):

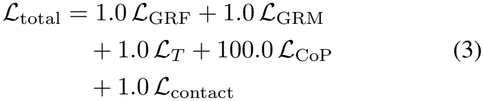

The GRF, GRM, T, and CoP predictions were masked by the predicted contact classification before computing the loss terms. We increased the weight for ℒ _CoP_ to improve CoP predictions, and since CoP had a smaller magnitude than the other output features. We only computed ℒ _CoP_ for frames where GRF was greater than 10 N.

For ℒ _GRF_, ℒ _GRM_, ℒ _*T*_, and ℒ _CoP_, we calculated the squared error for each component *d* (i.e., the right and left anterior-posterior, vertical, and mediolateral components), and averaged over the *B* samples in the batch. The total loss for the given metric was the sum of errors over all components *D* (4):

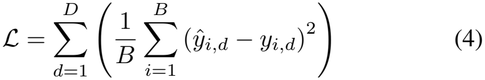

where *ŷ*_*i,d*_ and *y*_*i,d*_ are the predicted and force-plate measured values, respectively, for sample *i* and component *d*. For ℒ _contact_, we used binary cross entropy between the predicted contact probability *ĉ* and the contact classification labels *c* for both right *r* and left *l* feet (5):

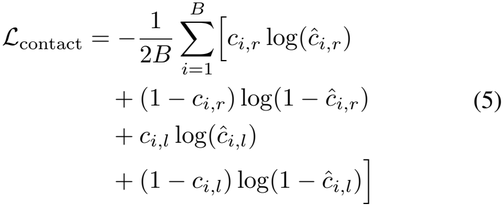

#### Training Algorithm

We trained DynamicsNet with the Adam optimizer, a batch size of 512, and a learning rate of 10^*−*4^. We used early stopping based on the development set loss, with a minimum improvement threshold of 0.01 and a patience of 10 epochs. After each epoch, we updated the saved model parameters if the development set loss decreased by at least 0.01 compared to the loss from the previously saved model. We trained DynamicsNet for a maximum of 72 hours or 100 epochs, whichever occurred first, unless the early stopping condition was met sooner. We performed various hyperparameter tuning experiments, including evaluating different core model architectures, ablating input features, and varying the optimizer type, batch size, learning rate, and loss terms. The final model contains 1,702,962 trainable parameters. Additional model training and hyperparameter tuning details can be found in Supplementary Note 3.

### E. Evaluation

#### DynamicsNet Overall Evaluation

To assess the overall performance of DynamicsNet’s vector outputs, we calculated the mean Euclidean norm of the difference between the predicted ***ŷ*** and measured ***y*** metrics over all evaluated output frames and both feet (*N* total samples), i.e., “Euclidean norm errors” [28] (6). We also evaluated mean absolute errors for each axis of CoP and GRF across both feet. We estimated 95% confidence intervals for the Euclidean norm and mean absolute errors by bootstrapping 2,000 samples by participant, with replacement. To remain agnostic to different global reference frame configurations among the AddBiomechanics Dataset’s composing studies, we rotated GRF, T, and GRM predictions and measurements so that the vertical axis was aligned with the global vertical axis, and the anterior-posterior and mediolateral axis errors were aligned with the pelvis forward and mediolateral directions (Supplementary Note 5). For CoP, we calculated the anterior-posterior and mediolateral errors in the calcaneus reference frame, only including errors for each foot during ground contact (i.e., when GRF measurements were greater than 0.01 N/kg). We also evaluated GRF and CoP errors over the contact phase and peak GRF error during walking, running, squat jump landings, and squat repetitions (Supplementary Note 5). We reported all errors for GRF in percent bodyweights (BW), for CoP in cm, and for T and GRM in Nm/kg. We used the F1 score to evaluate binary contact classification performance.

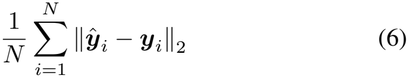

To compare DynamicsNet to other network architectures, we implemented five comparison models trained on the same dataset as DynamicsNet. These included a standard ST-GCN, LSTM, temporal convolutional network, and a fully-connected multilayer perceptron. We also adapted and evaluated GroundLinkNet [26], a convolutional neural network for predicting GRFs that was also originally trained on multiple activity types. More details about each comparison model implementation can be found in Supplementary Note 5.

#### Leave-One-Activity-Out Cross Validation

To assess DynamicsNet’s generalizability to unseen activity types, we performed leave-one-activity-out cross validation for six activities: balance, run, jump, lunge, squat, and stairs. We did not hold out walking, since it comprised about 70% of the training dataset. We initialized a new DynamicsNet model (with the same hyperparameters) in each cross validation iteration. We calculated the mean absolute error for GRF and CoP for each held-out activity and compared to the error when the activity was in the training dataset for the main DynamicsNet model. We also performed leave-one-activity-out cross validation using DynamicsNet without the physics-based input features to evaluate if these features improved generalizability to unseen activities.

#### Case Studies

We assessed DynamicsNet’s performance on three tasks relevant to rehabilitation monitoring, including both in- and out-of-distribution data. In the first two case studies, we tested DynamicsNet on unseen data collection and movement types. We evaluated loading asymmetry classification during squats and drop jumps from video-based OpenCap kinematics (Case Study 1), and estimation of external loading from optical motion capture for individuals with instrumented knee replacements performing different gait modifications (Case Study 2). In these two case studies, we also performed a preliminary assessment of joint moment estimation. In Case Study 3, we further analyzed the five individuals from a balance dataset in the held-out test set (Table II) to explore DynamicsNet’s ability to estimate CoP during postural sway. Further data processing and evaluation details can be found in Supplementary Note 5.

## III. Results

### A. Overall Evaluation

Over all activities in the test set, including swing and flight phases, DynamicsNet achieved Euclidean norm errors (95% confidence intervals) of 2.9 (2.4–3.3) %BW for GRF, 0.14 (0.10–0.19) Nm/kg for ground reaction moment, and 0.03 (0.01–0.06) Nm/kg for free torque (Table III). Over foot-ground contact periods, DynamicsNet CoP error was 2.2 (1.6– 3.0) cm. Compared to five other standard model architectures, DynamicsNet had 0.3 %BW lower Euclidean norm error for GRF than the best-performing comparison model (range: 3.2– 3.7 %BW), while CoP and ground reaction moment errors were comparable (Supplementary Table II).

**TABLE 3.**
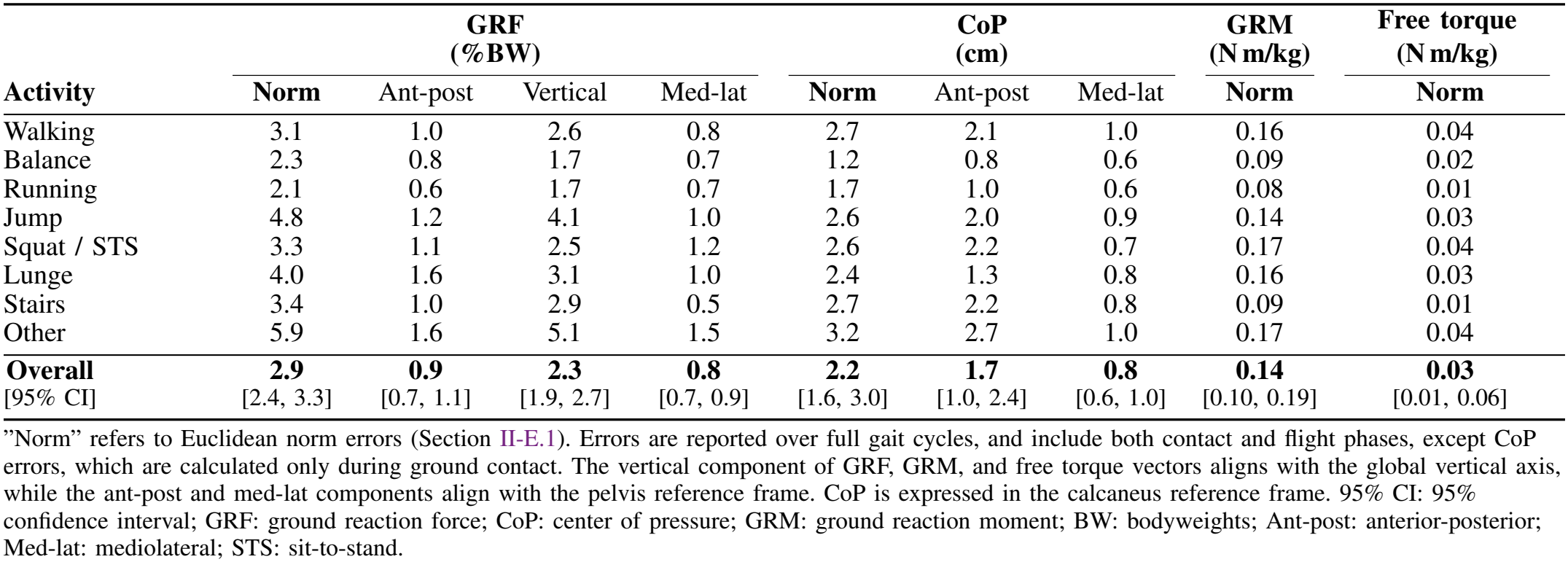
Mean Absolute Errors of DynamicsNet Across Test-Set Activities.

|  | **GRF<br>(%BW)** |  |  |  | **CoP<br>(cm)** |  |  | **GRM<br>(N m/kg)** | **Free torque<br>(N m/kg)** |
| **Activity** | **Norm** | Ant-post | Vertical | Med-lat | **Norm** | Ant-post | Med-lat | **Norm** | **Norm** |
|---|---|---|---|---|---|---|---|---|---|
| Walking | 3.1 | 1.0 | 2.6 | 0.8 | 2.7 | 2.1 | 1.0 | 0.16 | 0.04 |
| Balance | 2.3 | 0.8 | 1.7 | 0.7 | 1.2 | 0.8 | 0.6 | 0.09 | 0.02 |
| Running | 2.1 | 0.6 | 1.7 | 0.7 | 1.7 | 1.0 | 0.6 | 0.08 | 0.01 |
| Jump | 4.8 | 1.2 | 4.1 | 1.0 | 2.6 | 2.0 | 0.9 | 0.14 | 0.03 |
| Squat / STS | 3.3 | 1.1 | 2.5 | 1.2 | 2.6 | 2.2 | 0.7 | 0.17 | 0.04 |
| Lunge | 4.0 | 1.6 | 3.1 | 1.0 | 2.4 | 1.3 | 0.8 | 0.16 | 0.03 |
| Stairs | 3.4 | 1.0 | 2.9 | 0.5 | 2.7 | 2.2 | 0.8 | 0.09 | 0.01 |
| Other | 5.9 | 1.6 | 5.1 | 1.5 | 3.2 | 2.7 | 1.0 | 0.17 | 0.04 |
| **Overall** | **2.9** | **0.9** | **2.3** | **0.8** | **2.2** | **1.7** | **0.8** | **0.14** | **0.03** |
| [95% CI] | [2.4, 3.3] | [0.7, 1.1] | [1.9, 2.7] | [0.7, 0.9] | [1.6, 3.0] | [1.0, 2.4] | [0.6, 1.0] | [0.10, 0.19] | [0.01, 0.06] |

”Norm” refers to Euclidean norm errors (Section II-E.1). Errors are reported over full gait cycles, and include both contact and flight phases, except CoP errors, which are calculated only during ground contact. The vertical component of GRF, GRM, and free torque vectors aligns with the global vertical axis, while the ant-post and med-lat components align with the pelvis reference frame. CoP is expressed in the calcaneus reference frame. 95% CI: 95% confidence interval; GRF: ground reaction force; CoP: center of pressure; GRM: ground reaction moment; BW: bodyweights; Ant-post: anterior-posterior; Med-lat: mediolateral; STS: sit-to-stand.

Over the foot-ground contact phase, DynamicsNet reproduced GRF and CoP curve shapes for walking, running, squat jump landings, and squat repetitions (Fig. 2). Euclidean norm GRF errors were 4.7 %BW for walking, 5.8 %BW for running, 8.3 %BW for squat jumps, and 3.5 %BW for squats (Supplementary Table III). For predicting the peak GRF magnitude, mean absolute errors were 2.9 %BW for walking, 4.1 %BW for running, 13.7 %BW for squat jumps, and 3.4%BW for squats. CoP errors ranged from 0.9–3.4 cm in the anterior-posterior direction and 0.6–1.0 cm in the mediolateral direction (Supplementary Table III).

**Fig 2.**
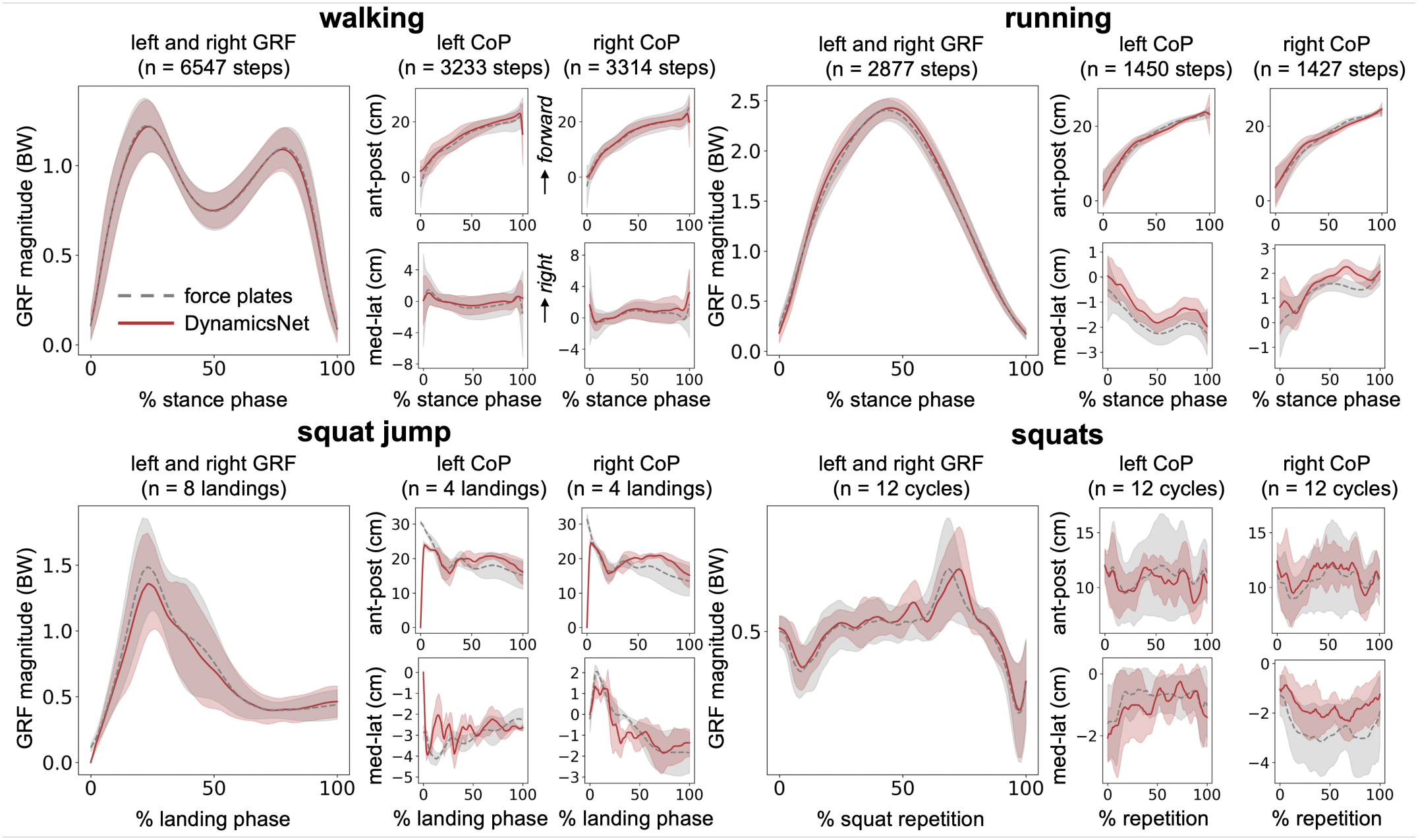
Mean ***±*** standard deviation (shaded) ground reaction force (GRF) vector magnitude in bodyweights (BW) and centers of pressure (CoP) in cm for DynamicsNet model estimates (solid red line) and force plate measurements (dotted gray line) over the region of interest for gait, jumps, and squats in the test set. The CoPs are expressed in the calcaneus reference frame of each foot.

### B. Leave-One-Activity-Out Cross Validation

Mean absolute errors for vertical GRF ranged from 2.8–6.2 %BW across held-out activities, which were 1.1–3.0%BW greater than in-distribution errors (Fig. 3). For example, DynamicsNet predicted GRF during running with 3.7 %BW error even without being trained on running data, compared to 1.7 %BW error when trained on running data.

**Fig 3.**
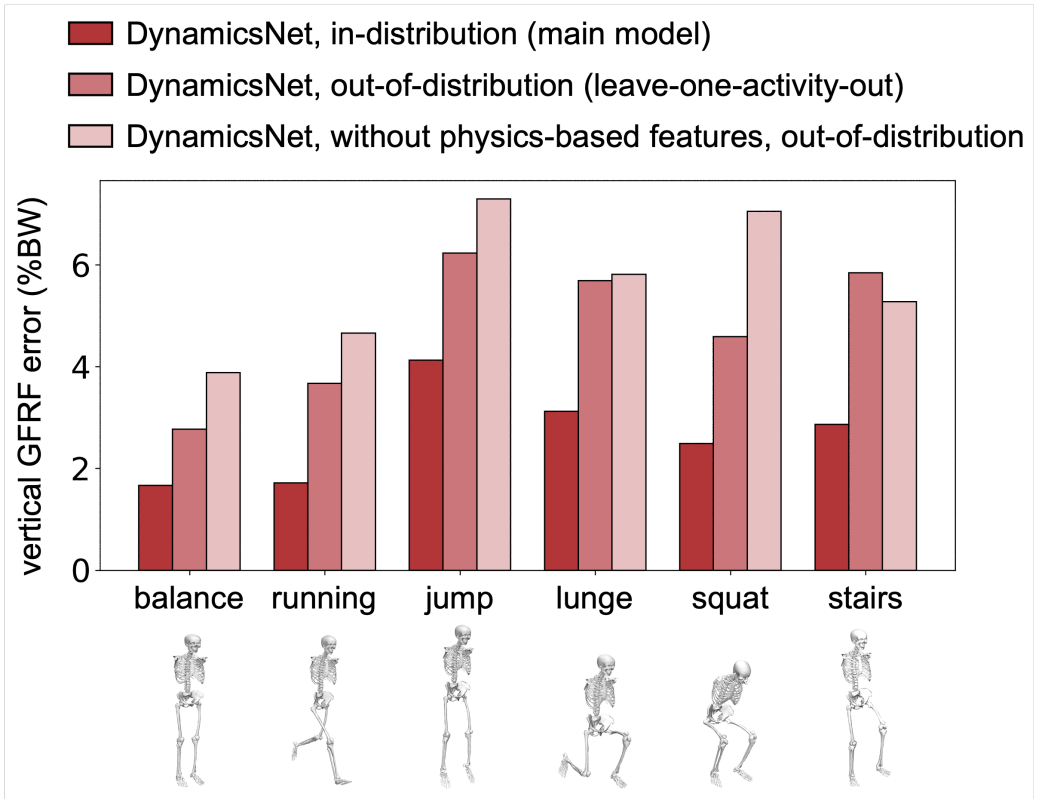
Vertical ground reaction force (GRF) mean absolute errors for six different activities, comparing when the activity is in-distribution (red), out-of-distribution from leave-one-activity-out cross validation (pink), and out-of-distribution with a version of DynamicsNet that does not use physics-based input features, including whole-body center of mass position and acceleration, zero moment point features, and whole-body angular momentum (light pink).

Using physics-based input features improved DynamicsNet’s performance on held-out activities, decreasing vertical GRF error by 0.1–2.5 %BW across standing, running, jumps, lunges, and squats in comparison to the model without these features, which had errors ranging from 3.9–7.3 %BW. However, using physics-based features increased error for stairs from 5.3 %BW to 5.8 %BW (Fig. 3), and resulted in smaller GRF error reductions for anterior-posterior and mediolateral directions (Supplementary Fig. 1A and B).

For CoP, mean absolute errors across held-out activities ranged from 1.4–4.6 cm in the anterior-posterior direction (Supplementary Fig. 1C) and 0.8–1.3 cm in the mediolateral direction (Supplementary Fig. 1D).

### C. Case Study 1: detecting loading asymmetries during squats and drop jumps from OpenCap video

DynamicsNet had 90% accuracy in classifying natural vs. asymmetric squats compared to 85% for OpenCap simulations [4], and both methods had 85% accuracy for classifying drop jump asymmetries (Fig. 4A). DynamicsNet and simulation had similar areas under the curve (0.77–0.90) and optimal symmetry index thresholds for both activities (1.02–1.15; Supplementary Table IV).

**Fig 4.**
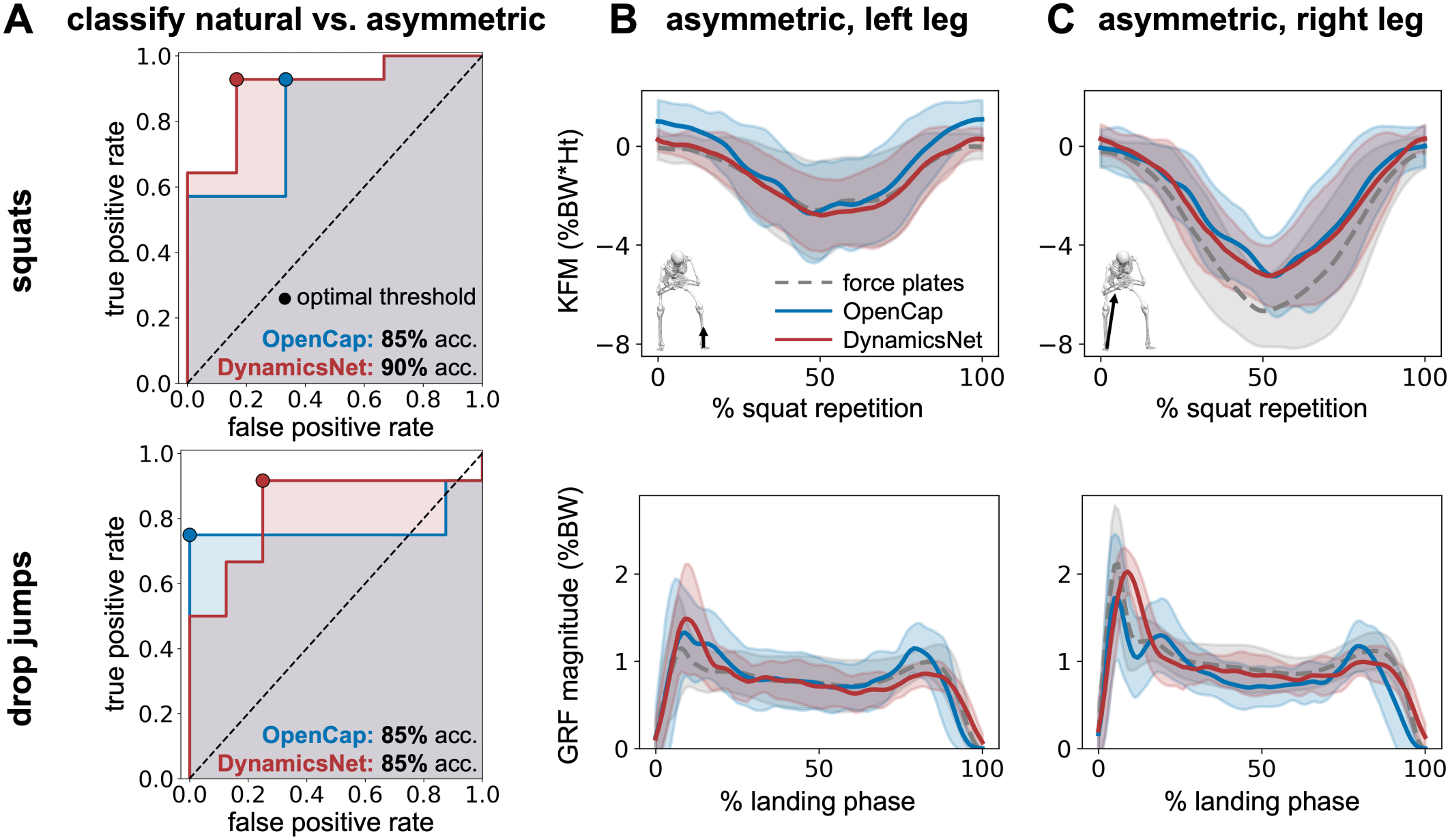
Comparing OpenCap musculoskeletal simulation (blue) and DynamicsNet (red) for detecting loading asymmetries during squats (top row) and drop jumps (bottom row). **(A)** Receiver operator characteristic (ROC) curves for classifying natural vs. asymmetric (less force under the left foot) conditions, using an inter-limb symmetry index [6] based on peak knee flexion moment (KFM) for squats and peak ground reaction force (GRF) for drop jumps. At each method’s optimal asymmetry threshold (circle marker), DynamicsNet and OpenCap had similar accuracies (acc.) for classifying natural vs. asymmetric squats and drop jumps. **(B, C)** Mean KFM ***±*** standard deviation (shaded) in percent bodyweights (BW) times height (Ht) during asymmetric squat repetitions (top row) and mean GRF magnitude ***±*** standard deviation (shaded) in percent bodyweights (BW) for asymmetric drop jump landings (bottom row), calculated from motion capture-based kinematics and force plate measurements (dotted, gray), OpenCap-based kinematics and musculoskeletal simulation (solid, blue), and OpenCap-based kinematics and DynamicsNet (solid, red).

DynamicsNet had lower error for estimating knee flexion moment over squat repetitions, GRF over drop jump landings, and peak values for asymmetric conditions compared to simulation (Fig. 4B and C; Supplementary Fig. 2; Supplementary Table V). Averaged across natural and asymmetric drop jumps, squats, and walking in the OpenCap validation dataset, DynamicsNet had lower GRF error than simulation (vertical: 11.4 vs. 14.3 %BW), but higher average joint moment error (1.73 vs. 1.44 %bodyweights*height [%BW*Ht]; Supplementary Table VI).

### D. Case Study 2: estimating external loading during knee osteoarthritis gait modifications

DynamicsNet reconstructed GRF curves for natural walking and six different gait modifications across three individuals with total knee replacements (Fig. 5A). DynamicsNet had strong linear and rank correlations with force plate measurements for estimating changes in early-stance peak GRF induced by gait modifications (*r*=0.95, *ρ*=0.92; Fig. 5B). Across all trials and participants, the mean absolute errors at the early-stance peak, late-stance peak, and over stance phase were 2.9 %BW, 6.4 %BW, and 7.9 %BW, respectively (Supplementary Table VII).

**Fig 5.**
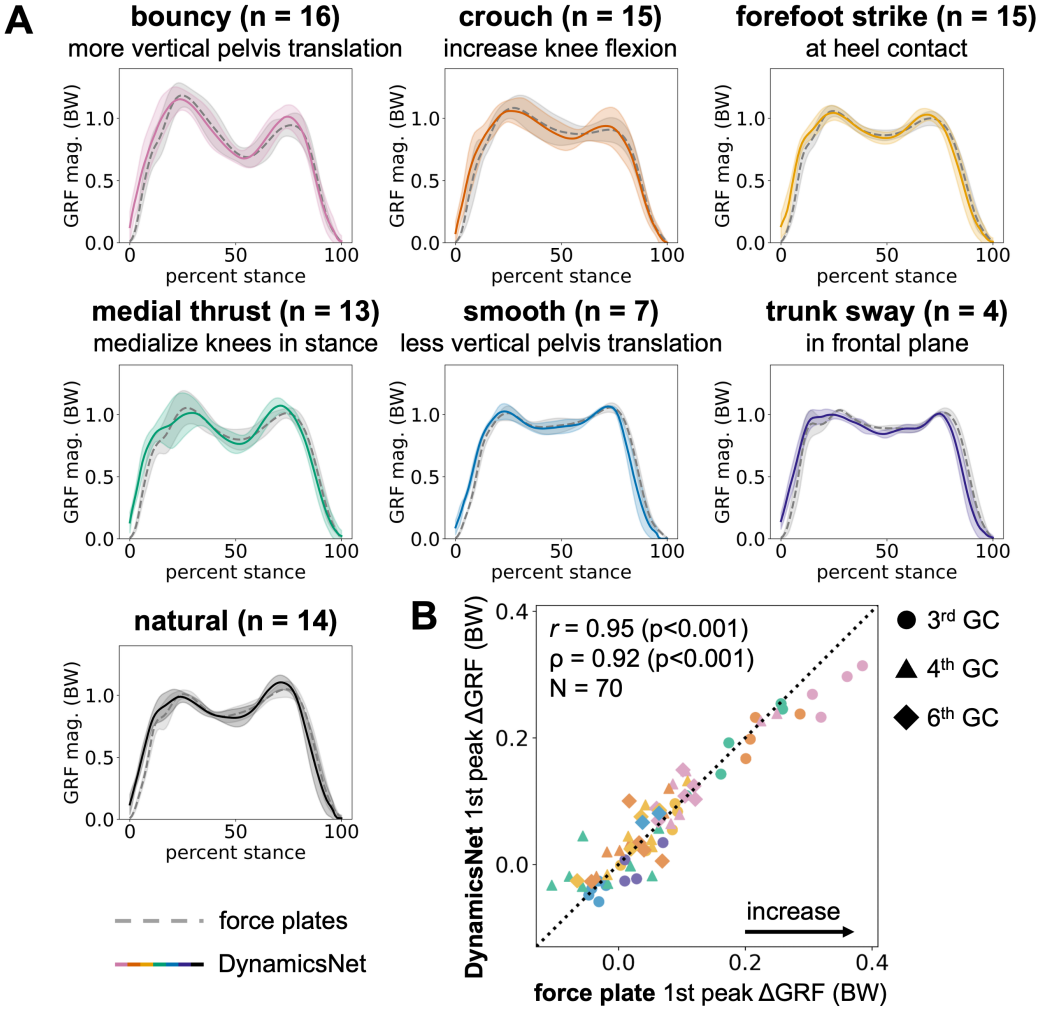
**(A)** Mean ***±*** standard deviation (shaded) ground reaction force (GRF) magnitude in bodyweights (BW) for DynamicsNet model estimates (solid line) and force plate measurements (dotted gray line) over stance phase for an unseen dataset of optical motion capture-based kinematics of six different gait modifications (top two rows) and natural walking (bottom left) from three participants in the 3rd, 4th, and 6th “Grand Challenge” (GC) competitions [38], [39]. **(B)** DynamicsNet predictions vs. force plate measurements for changes in first peak GRF induced by gait modifications. Changes were calculated by subtracting the average first peak GRF over natural walking trials from each gait modification trial (marker color) for each participant (marker shape); thus, positive changes indicate increases in peak GRF from natural walking. The Pearson correlation coefficient (***r***) and Spearman correlation coefficient (***ρ***) with p-values, and sample size for each correlation (N) are shown.

For knee adduction moment, the error at the first peak was 0.76 %BW*Ht, which is smaller than the 95% confidence minimal detectable change of 1.0 %BW*Ht [51]. Overall, using DynamicsNet estimates in inverse dynamics tended to overestimate the knee adduction moment, especially the second peak, with a mean absolute error of 1.19 %BW*Ht (Supplementary Fig. 3; Supplementary Table VII).

We also evaluated how well DynamicsNet could detect the change in early-stance peak knee adduction moment induced by trunk sway gait from video in the OpenCap validation dataset [6]. DynamicsNet overestimated this change by 4.75%, while musculoskeletal simulation underestimated by 4.20% (Supplementary Fig. 4A). Over stance phase, DynamicsNet estimated knee adduction moment with less error than simulation (natural walking: 0.39 vs. 0.80 %BW*Ht, trunk sway: 0.54 vs. 0.75 %BW*Ht; Supplementary Fig. 4B and C; Supplementary Table V).

### E. Case Study 3: detecting differences in center of pressure during postural sway

DynamicsNet captured overall trends in net center-of-pressure area differences, accurately ranking three of the five participants (Fig. 6). As shown in the 95% prediction ellipse plots, while DynamicsNet predictions had offsets in the anterior-posterior and mediolateral directions compared to force plates for some trials, the size and shape of the ellipsoids were still similar (e.g., participant S13). The mean absolute error for net center-of-pressure area over all participants and trials was 0.47 cm^2^. This performance may be sufficient to detect meaningful changes in net center-of-pressure area, since the error is smaller than the 0.99 cm^2^ within-subject variability in healthy adults [52] and the 3.13-5.21 cm^2^ minimal detectable change in older adults [53] and clinical populations [54].

**Fig 6.**
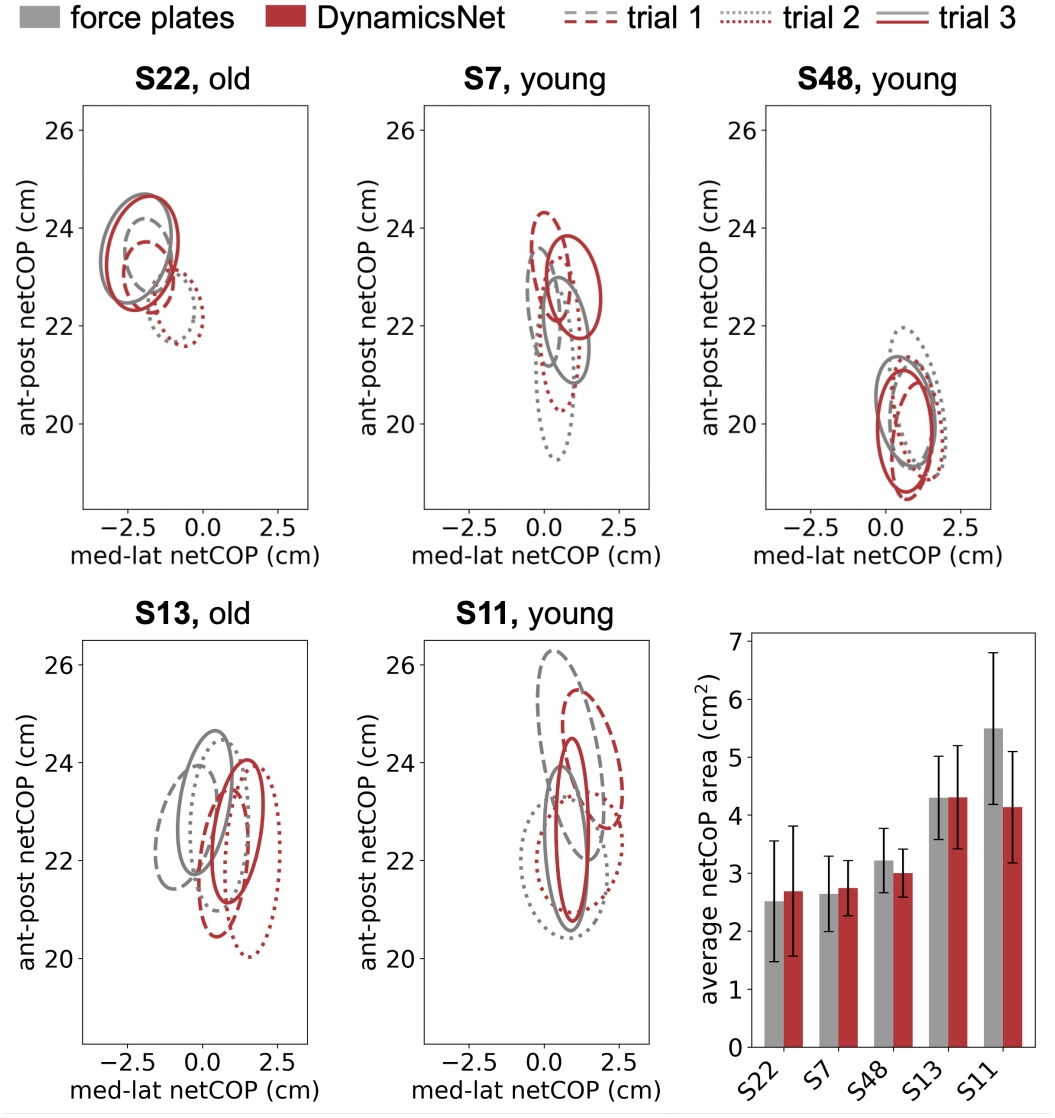
DynamicsNet predictions of net center of pressure during balance tasks. The 95% prediction ellipse of the net center of pressure (netCOP) [40], [55], [56] calculated from force plate measurements (gray) and DynamicsNet estimates (red) for five individuals from the Santos *et al*., 2017 balance dataset [40] in the test set (participant IDs S22, S7, S48, S13, and S11). Anterior-posterior (ant-post) and mediolateral (med-lat) directions are shown on the y and x axes, respectively. The participants performed three minute-long balance trials with eyes closed on a rigid surface. Shown in the bottom right is the average netCOP area of the 95% prediction ellipses over the three trials (standard deviation error bar) for each participant. The participants are ranked from lowest to highest average netCOP area from left to right, based on force plate measurements.

### F. Inference Speed

Over the 2.9 hours of test set data (Table II), DynamicsNet inference took about 3 minutes with a NVIDIA A40 GPU and batch size of 512. For a single squat repetition from the OpenCap validation dataset, DynamicsNet inference took 6.2±1.2 seconds on a personal computer with a 10-core CPU (no GPU), which is over 300 times faster than the 35 minutes for OpenCap’s musculoskeletal simulation method [4], [6].

## IV. Discussion

We developed and tested DynamicsNet, a generalizable neural network that estimates human motion dynamics from kinematic inputs across diverse motion types and applications. Across clinically relevant tasks for gait, jumps, squats, and balance, DynamicsNet captured inter-group differences in ground reaction forces, joint moments, and centers of pressure, even on input and motion types that the model was not trained on. For detecting loading asymmetries from video, DynamicsNet achieved equal or greater accuracy compared to musculoskeletal simulation, with over 300 times faster speed and without the need for expert parameter tuning. Our results suggest that DynamicsNet could be used to rapidly estimate human motion dynamics across daily and athletic activities, enabling large-scale research studies and future rehabilitation monitoring and sports coaching.

When evaluating a generalizable model, it is important to characterize performance across different activities and populations within and outside of the model’s training dataset. We demonstrated that DynamicsNet generalizes across unseen activities and clinical populations (e.g., individuals with knee replacements from knee osteoarthritis) while retaining low errors on in-distribution data. While we cannot make direct comparisons with previous work due to different test data and evaluation methods, DynamicsNet’s vertical GRF predictions for in- and out-of-distribution activities are competitive with previous best-performing methods, both data-driven and physics-based (Tables I and III; Figs. 2 and 3). To enable more rigorous comparison between studies in the future, we provide a framework for reporting that includes GRF, ground reaction moment, and joint moment error in units of body mass or bodyweights. Our evaluation framework also includes mean Euclidean norm error to characterize overall vector predictions [28] (6), in addition to mean absolute error for evaluating performance along each axis. Explicitly stating whether errors are calculated over the full motion (including flight phases) or only during contact periods helps contextualize model performance. We hope that this evaluation framework along with our refined AddBiomechanics Dataset, further cleaned for accurate force plate measurements and inverse kinematics, can promote continued development of dynamics estimation methods.

Although walking comprised about 70% of the training set [28], DynamicsNet still achieved strong performance on underrepresented motion types, including squats and lunges. Using activity imbalance weighting during training decreased GRF error on underrepresented activities, with decreases of up to 0.7 %BW for “other” activities (including yoga and sports movements), while errors for walking minimally changed (Supplementary Table VIII). DynamicsNet’s largest errors were still from the least represented activities, including jumps (Tables II and III). However, the model’s performance may be sufficient for some applications. For example, in a previous study, athletes who subsequently injured their anterior cruciate ligament had 30 %BW greater peak GRF during jump landings in comparison to un-injured athletes [57]. DynamicsNet’s peak GRF errors during squat jump landings of 13.7 %BW (Fig. 2) suggest the tool could detect these differences. To improve predictions of high impact forces, future work could train with more jump data and use loss terms that prioritize peak GRF [25].

A generalizable dynamics model should be flexible to different kinematic input types beyond marker-based motion capture. Even without training on video data, DynamicsNet classified natural vs. asymmetric squats and drop jumps from OpenCap smartphone videos with at least 85% accuracy (Fig. 4). Using marker-based motion capture kinematics resulted in smaller GRF and joint moment errors compared to video-based inputs (Supplementary Table VI; Supplementary Note 5). Thus, continuing to improve the accuracy of video-based inverse kinematics compared to marker-based motion capture will likely improve DynamicsNet’s performance on video-based inputs. Still, DynamicsNet’s GRF predictions from video could help mitigate common motion reconstruction artifacts in computer vision, such as foot sliding and ground penetration [58]–[60], and could also improve activity recognition [61]. Future work could also test kinematic inputs from inertial measurement units to evaluate DynamicsNet’s use for wearable-based estimates of dynamics and extended duration data collections [62]. Incorporating other wearable sensors such as electromyography and shoe insoles could also improve dynamics estimation, especially for non-cyclic tasks [63].

Our preliminary evaluation of using DynamicsNet predictions in inverse dynamics to estimate joint moments suggests potential for clinical utility, along with areas for further refinement (Fig. 4; Supplementary Figs. 3 and 4; Supplementary Table VII). Joint moments are sensitive to centers of pressure, which can be challenging to estimate, in part because the force plate measurements used for training can be noisy when GRF is low. While we constrained center of pressure predictions to be near the feet, which recent work also used to improve downstream joint moment estimates [64], DynamicsNet’s average center of pressure error of 2.2 cm over contact phases may currently be insufficient for some research and clinical applications. However, our joint moment errors still fell within a range of clinically meaningful thresholds. For example, for knee osteoarthritis, changes in early-stance peak knee adduction moment of 0.5-2.2 %BW*Ht are associated with medial knee osteoarthritis presence and progression [2],[65]–[67]. DynamicsNet had errors lower than this threshold for natural walking measured with OpenCap (Supplementary Table V), and the Grand Challenge case study estimates across gait modifications were below or within the threshold range, with an average error of 0.76 %BW*Ht (Supplementary Table VII). Machine learning models that solely predict center of pressure [21] or joint moments directly [48], [49], [68] could further improve accuracy for both metrics by simplifying the training objective.

It is important to acknowledge a few limitations of our work. First, our kinematics do not incorporate arm motion since many AddBiomechanics Dataset studies did not have arm markers. Although DynamicsNet was already robust to torso and lower-body kinematics computed from a full-body model with arms in the OpenCap case studies (Fig. 4), future work could explore using upper limb kinematics as DynamicsNet inputs to improve the model’s ability to account for arm motion. Second, although DynamicsNet had less than 6 %BW error on underrepresented activities (Table III), we used upsampling techniques during training that may not be representative of a larger distribution. Incorporating more training and test data from jumps, squats, lunges, stairs, and other unique activities in a diverse population would further improve DynamicsNet’s generalizability. Third, DynamicsNet was mainly trained and evaluated on data from healthy adults. While we included older adults and individuals with instrumented knee replacements in our case studies, DynamicsNet’s generalizability could allow easier fine-tuning to other clinical and athletic applications, compared to training a new model from scratch. Finally, there is a tradeoff between training machine learning models to match force plate measurements, which are not dynamically consistent with the input kinematics (i.e., result in nonzero pelvis residual forces) vs. maintaining perfect dynamic consistency in musculoskeletal simulations. Hybrid approaches could include supervising joint moments during training with differentiable physics engines [69] and tracking machine learning GRF estimates in simulation [21].

## V. Conclusion

We developed DynamicsNet, a machine learning model that rapidly estimates ground reaction forces, centers of pressure, and ground reaction moments from a combination of joint and body segment kinematics and physics-based features. DynamicsNet is one of the first machine learning models that can accurately estimate human motion dynamics for diverse daily and athletic activities, achieving less than 5 percent bodyweights mean absolute error for estimating ground reaction forces across gait, postural sway, jumps, and squats. DynamicsNet also generalizes to motions and clinical populations it was not trained on, such as for estimating changes in early-stance knee loading in individuals with knee replacements walking with different gait modifications. Notably, our results suggest that even without being trained on video-based kinematics, DynamicsNet offers a faster, more automated, and in some cases, more accurate method for dynamics estimation than musculoskeletal simulation. Thus, our tool could unlock rapid, accurate dynamics estimation for the thousands of users of OpenCap, the smartphone video-based tool for estimating human motion kinematics. We hope that by sharing our models, data, and code, future studies can perform systematic out-of-lab evaluation of DynamicsNet, for a variety of kinematic input and activity types and within clinical settings.

## Appendix I

## Supplementary Materials

Supplemental methods and results can be found in the Supplementary Materials accompanying this manuscript.

## Appendix II

## Code and Data Availability

The trained models (main DynamicsNet model, cross validation models, and comparison models), code, and the refined AddBiomechanics Dataset are available at: https://janellekaneda.github.io/DynamicsNet-project-page/.

## Acknowledgment

The authors thank Keenon Werling for feedback on the project and contributions to AddBiomechanics and the AddBiomechanics Dataset.

