## Supplementary Materials for "DynamicsNet: A generalizable neural network for estimating human motion dynamics from kinematics across daily and athletic activities"

### TABLE OF CONTENTS



- SUPPLEMENTARY FIGURES AND TABLES 2
- SUPPLEMENTARY INFORMATION 16
  - Supplementary Note 1: dataset cleaning and processing. 16
    - Systematic cleaning and pruning criteria 16
    - Manual review 17
    - Activity type classification 17
  - Supplementary Note 2: computing DynamicsNet features. 17
  - Supplementary Note 3: model architecture and training details. 18
    - DynamicsNet LSTM 18
    - Center of pressure constraint 18
    - Model training 18
  - Supplementary Note 4: programming and hardware details. 19
  - Supplementary Note 5: evaluation details. 19
    - Vector transformation for error calculations 19
    - Contact phase-only evaluations 20
    - Comparison models 20
    - Case Study details 20
      - Case Study 1: detecting loading asymmetries during squats and drop jumps from OpenCap video 20
      - Case Study 2: estimating external loading during knee osteoarthritis gait modifications 21
      - Case Study 3: detecting differences in center of pressure during postural sway 22
    - Comparing kinematics from video vs. optical motion capture in the OpenCap validation dataset 22
- REFERENCES 23

### SUPPLEMENTARY FIGURES AND TABLES

**Supplementary Table Ⅰ.** List of input features for each joint node in the graph of DynamicsNet’s spatiotemporal graph convolutional network. Three-dimensional features (with x, y, and z axes) are expressed in the pelvis reference frame.

| GNN Graph Node (feature dimension) | Input Feature (axes) |
| --- | --- |
| Back joint (6) | Joint angles: lumbar extension, lumbar bending, lumbar rotation |
| | Back joint center trajectory (x, y, z) |
| Pelvis (27) | Pelvis linear velocity (x, y, z) |
| | Pelvis linear acceleration (x, y, z) |
| | Pelvis angular velocity (x, y, z) |
| | Pelvis angular acceleration (x, y, z) |
| | Whole-body center of mass acceleration (x, y, z) * |
| | Whole-body center of mass position (x, y, z) * |
| | Whole-body angular momentum (x, y, z) * |
| | Zero moment point, residual force (x, y, z) * |
| | Zero moment point, residual moment (x, y, z) * |
| Right and left hip joint (6 each) | Joint angles: hip flexion, hip adduction, hip rotation |
| | Hip joint center trajectory (x, y, z) |
| Right and left knee joint (4 each) | Joint angle: knee angle |
| | Knee joint center trajectory (x, y, z) |
| Right and left ankle joint (4 each) | Joint angle: ankle angle |
| | Ankle joint center trajectory (x, y, z) |
| Right and left subtalar joint (10 each) | Joint angle: subtalar angle |
| | Subtalar joint center trajectory (x, y, z) |
| | Calcaneus body position (x, y, z) |
| | Calcaneus body velocity (x, y, z) |
| Right and left metatarsophalangeal (MTP) joint (13 each) | Joint angle: MTP angle |

| | |
|---|---|
| | MTP joint center trajectory (x, y, z) |
| | Toe body position (x, y, z) |
| | Toe body velocity (x, y, z) |
| | Zero moment point, location (x, y, z) * |

** physics-based feature computed from kinematic states*

**Supplementary Table Ⅱ.** Mean absolute errors over all activities in the test set for DynamicsNet (top row) compared to other model architectures for predicting ground reaction force (GRF) in percent bodyweights (BW), center of pressure (CoP), ground reaction moment (GRM), and free torque. The vertical component of GRF, GRM, and free torque aligns with the global vertical axis, while the anterior-posterior (ant-post) and mediolateral (med-lat) components align with the pelvis reference frame. CoP is expressed in the calcaneus reference frame, and error was only calculated during ground contact. LSTM = long short-term memory; ST-GCN = spatiotemporal graph convolutional network; MLP = multilayer perceptron; TCN = temporal convolutional network.

| **Model** | **GRF norm (%BW)** | GRF ant-post (%BW) | GRF vertical (%BW) | GRF med-lat (%BW) | **CoP norm (cm)** | CoP ant-post (cm) | CoP med-lat (cm) | **GRM norm (Nm/kg)** | **Free torque norm (Nm/kg)** |
|---|---|---|---|---|---|---|---|---|---|
| **DynamicsNet** | 2.9 | 0.9 | 2.3 | 0.8 | 2.2 | 1.7 | 0.8 | 0.14 | 0.03 |
| **ST-GCN** | 3.2 | 1.1 | 2.4 | 0.9 | 2.2 | 1.7 | 0.9 | 0.15 | 0.03 |
| **LSTM** | 3.2 | 1.0 | 2.5 | 0.9 | 2.3 | 1.8 | 0.8 | 0.15 | 0.04 |
| **GroundLinkNet (adapted) [1]** | 3.4 | 1.3 | 2.6 | 1.0 | 2.3 | 1.7 | 0.8 | 0.15 | 0.04 |
| **MLP** | 3.6 | 1.2 | 2.8 | 1.0 | 2.2 | 1.7 | 0.8 | 0.15 | 0.04 |
| **TCN** | 3.7 | 1.2 | 3.0 | 1.0 | 2.3 | 1.7 | 0.8 | 0.16 | 0.04 |

**Supplementary Table Ⅲ.** Additional error metrics accompanying the four main activities plotted in Figure 2. BW = bodyweights.

| Activity | Euclidean GRF error (%BW) | Euclidean GRF error (% of force plate-derived peak force) | Peak GRF magnitude error (%BW) | Center of pressure mean absolute error, anterior-posterior (cm) | Center of pressure mean absolute error, mediolateral (cm) |
| --- | --- | --- | --- | --- | --- |
| Walking | 4.7 | 3.8 | 2.9 | 2.2 | 1.0 |
| Running | 5.8 | 2.4 | 4.1 | 0.9 | 0.6 |
| Squat jump | 8.3 | 5.1 | 13.7 | 3.4 | 0.7 |
| Squats | 3.5 | 5.3 | 3.4 | 2.3 | 0.7 |

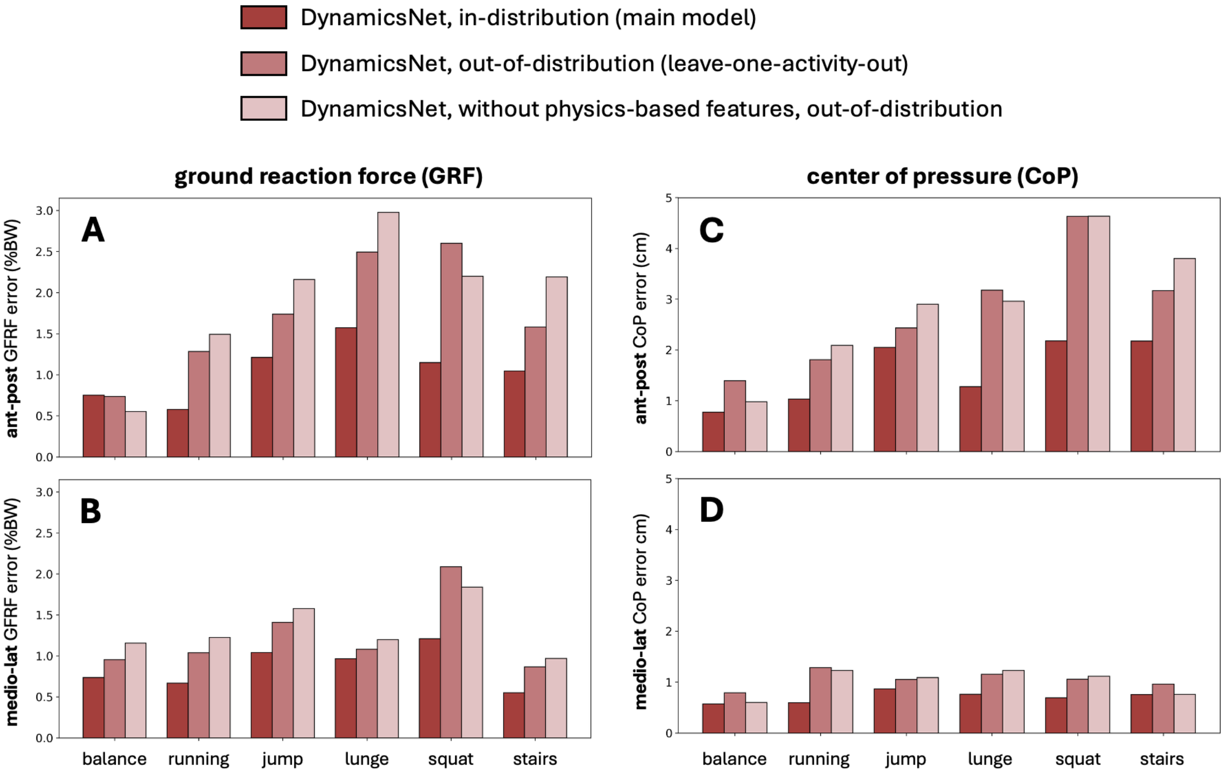


**Supplementary Figure 1.** Anterior-posterior (ant-post) and mediolateral (medio-lat) ground reaction force (GRF; **A, B**) and center of pressure (CoP; **C, D**) mean absolute errors for six different activities, comparing when the activity is in-distribution (red), out-of-distribution from leave-one-activity-out cross validation (pink), and out-of-distribution with a version of DynamicsNet that does not use physics-based input features (light pink). GRF errors are expressed in the horizontal projection of the pelvis reference frame onto the ground plane, and CoP errors are expressed in the calcaneus reference frame.

**Supplementary Table Ⅳ.** Area under the receiver operator curve and optimal symmetry index thresholds for classifying natural vs. asymmetric squats and drop jumps for musculoskeletal simulation and DynamicsNet. The optimal symmetry index threshold was calculated from optimizing the Youden’s index (sensitivity + specificity - 1) for each method.

| Activity | Method | Area under the curve | Optimal symmetry index threshold * |
|---|---|---|---|
| Squats | Simulation | 0.83 | 1.02 |
| | DynamicsNet | 0.90 | 1.15 |
| Drop jumps | Simulation | 0.77 | 1.11 |
| | DynamicsNet | 0.83 | 1.08 |

* *The symmetry index threshold for ground-truth labels was 1.10* [1]

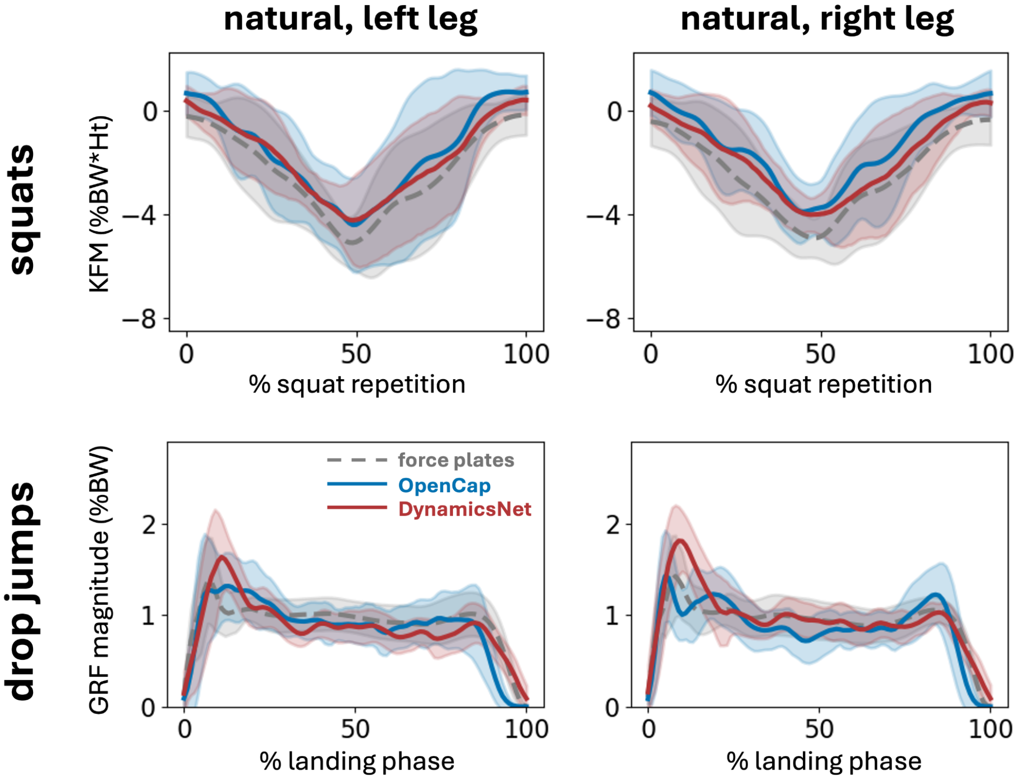


**Supplementary Figure 2.** Mean knee flexion moment (KFM) ± standard deviation (shaded) in percent bodyweights times height (%BW*Ht) during natural squat repetitions (top row) and mean GRF magnitude ± standard deviation (shaded) in percent bodyweights (BW) for natural drop jump landings (bottom row), calculated from motion capture-based kinematics and force plate measurements (dotted, gray), OpenCap-based kinematics and musculoskeletal simulation (solid, blue), and OpenCap-based kinematics and DynamicsNet (solid, red).

**Supplementary Table Ⅴ.** The mean absolute error (standard deviation) over the region of interest (ROI) and the peak during the ROI for 1) knee flexion moment in percent bodyweights times height (%BW*Ht) during symmetric and asymmetric squats, 2) ground reaction force magnitude (calculated as the mean Euclidean norm error, %BW) during symmetric and asymmetric drop jumps, and 3) knee adduction moment (%BW*Ht) during natural and trunk sway walking, from OpenCap simulations and DynamicsNet predictions. The ground-truth classifications for squats and drop jumps were determined using a symmetry index threshold of 1.10 [1], while the walking classifications were from the instructed conditions.

| Activity and metric | Ground-truth classification (# of reps) | Side | Mean absolute error region | OpenCap simulation | DynamicsNet |
|---|---|---|---|---|---|
| **Squats**<br><br>Knee flexion moment (%BW*Ht) | **symmetric (18)** | left | ROI | 1.15 (0.52) | 0.76 (0.26) |
| | | | peak | 1.18 (0.88) | 1.35 (0.68) |
| | | right | ROI | 1.12 (0.26) | 0.79 (0.27) |
| | | | peak | 0.62 (0.42) | 0.93 (0.50) |
| | **asymmetric (42)** | left | ROI | 0.99 (0.37) | 0.58 (0.22) |
| | | | peak | 1.36 (1.13) | 0.78 (0.61) |
| | | right | ROI | 1.24 (0.46) | 1.02 (0.44) |
| | | | peak | 1.33 (0.74) | 1.56 (0.85) |
| **Drop jumps**<br><br>Ground reaction force (%BW) | **symmetric (24)** | left | ROI | 28.7 (4.6) | 25.2 (4.2) |
| | | | peak | 24.1 (19.2) | 32.1 (21.7) |
| | | right | ROI | 28.1 (5.4) | 24.1 (3.6) |
| | | | peak | 32.8 (20.4) | 34.3 (18.4) |
| | **asymmetric (34)** | left | ROI | 27.1 (6.7) | 23.8 (3.9) |
| | | | peak | 41.8 (35.6) | 39.7 (25.8) |
| | | right | ROI | 32.5 (5.7) | 27.0 (3.9) |
| | | | peak | 55.6 (38.9) | 48.0 (31.2) |
| **Walking**<br><br>Knee adduction moment (%BW*Ht) | **natural (30)** | left | ROI | 0.80 (0.18) | 0.39 (0.15) |
| | | | peak (early-stance) | 0.52 (0.39) | 0.31 (0.25) |
| | **trunk sway (30)** | left | ROI | 0.75 (0.19) | 0.54 (0.17) |
| | | | peak (early-stance) | 0.49 (0.41) | 0.66 (0.56) |

**Supplementary Table Ⅵ.** Mean absolute errors for ground reaction force (GRF) in percent bodyweights (BW) and average joint moments in percent bodyweights times height (%BW*Ht) for OpenCap simulations (dark gray, left column) compared to using OpenCap video-based kinematics (dark gray, middle column) and optical motion capture-based kinematics (dark gray, right column) in DynamicsNet, across natural and asymmetric drop jumps, walking, and squats. The mean over all activities and conditions is bolded on the bottom. The mean absolute errors as a percentage of the range of the gold-standard values (optical motion capture and force plates) are shown in parentheses. The ranges of joint moment predictions are also shown.

| Instructed activity (total no. repetitions) | Metric | OpenCap simulation (video IK) | DynamicsNet (video IK) | DynamicsNet (motion capture IK) |
|---|---|---|---|---|
| **Drop jump (n=29) *** | Vertical GRF [%BW] | 25.0 (13.7%) | 21.3 (11.8%) | 14.8 (8.3%) |
| | Anterior-posterior GRF [%BW] | 8.9 (17.2%) | 7.8 (15.1%) | 4.6 (8.8%) |
| | Medio-lateral GRF [%BW] | 5.3 (28.9%) | 4.2 (22.8%) | 3.2 (17.4%) |
| | Joint moments [%BW*Ht] | 2.47 (1.16-5.57, 25%) | 3.66 (0.89-9.67, 31%) | 1.75 (0.74-3.32, 17%) |
| **Asymmetric drop jump (n=29) *** | Vertical GRF [%BW] | 25.6 (13.9%) | 22.0 (12.4%) | 15.6 (8.7%) |
| | Anterior-posterior GRF [%BW] | 8.7 (17.6%) | 7.9 (16.4%) | 4.9 (9.7%) |
| | Medio-lateral GRF [%BW] | 4.7 (24.6%) | 3.8 (19.6%) | 3.4 (17.4%) |
| | Joint moments [%BW*Ht] | 2.69 (1.06-6.14, 23%) | 4.00 (0.90-11.26, 30%) | 2.14 (0.72-4.48, 16%) |
| **Walking (n=30)** | Vertical GRF [%BW] | 8.2 (7.5%) | 6.4 (5.8%) | 4.3 (4.0%) |
| | Anterior-posterior GRF [%BW] | 2.1 (6.7%) | 1.9 (6.4%) | 1.3 (4.3%) |
| | Medio-lateral GRF [%BW] | 1.1 (17.1%) | 0.9 (13.9%) | 0.7 (11.0%) |
| | Joint moments [%BW*Ht] | 0.75 (0.20-1.32, 19%) | 0.77 (0.25-1.48, 24%) | 0.34 (0.03-0.70, 10%) |
| **Walking trunk sway (n=30)** | Vertical GRF [%BW] | 9.4 (8.5%) | 5.9 (5.4%) | 4.1 (3.7%) |
| | Anterior-posterior GRF [%BW] | 2.5 (8.3%) | 2.0 (6.7%) | 1.4 (4.6%) |
| | Medio-lateral GRF [%BW] | 1.2 (15.9%) | 1.0 (14.6%) | 0.8 (10.8%) |
| | Joint moments [%BW*Ht] | 0.80 (0.21-1.29, 20%) | 0.78 (0.28-1.33, 25%) | 0.37 (0.03-0.69, 13%) |
| **Squat (n=30)** | Vertical GRF [%BW] | 6.4 (19.9%) | 4.1 (12.7%) | 3.1 (9.5%) |
| | Anterior-posterior GRF [%BW] | 1.3 (36.3%) | 1.2 (32.9%) | 1.0 (25.9%) |
| | Medio-lateral GRF [%BW] | 5.7 (85.1%) | 2.0 (28.7%) | 1.7 (24.7%) |
| | Joint moments [%BW*Ht] | 0.94 (0.11-1.99, 43%) | 0.57 (0.10-0.86, 27%) | 0.46 (0.00-0.73, 21%) |
| **Asymmetric squat (n=30)** | Vertical GRF [%BW] | 11.1 (33.9%) | 9.0 (27.2%) | 6.5 (18.6%) |
| | Anterior-posterior GRF [%BW] | 1.5 (42.4%) | 1.4 (37.1%) | 1.3 (34.9%) |
| | Medio-lateral GRF [%BW] | 4.2 (77.9%) | 1.8 (31.9%) | 1.4 (23.9%) |
| | Joint moments [%BW*Ht] | 1.00 (0.13-1.97, 55%) | 0.60 (0.12-1.07, 30%) | 0.49 (0.01-0.91, 23%) |
| **Mean over all activities** | **Vertical GRF [%BW]** | **14.3 (16.2%)** | **11.4 (12.5%)** | **8.1 (8.8%)** |
| | **Anterior-posterior GRF [%BW]** | **4.1 (21.4%)** | **3.7 (19.1%)** | **2.4 (14.7%)** |

| | | | | |
|---|---|---|---|---|
| | **Medio-lateral GRF [%BW]** | **3.7 (41.6%)** | **2.3 (21.9%)** | **1.9 (17.5%)** |
| | **Joint moments [%BW*Ht]** | **1.44 (31%)** | **1.73 (28%)** | **0.93 (17%)** |

** two drop jump trials (one natural and one asymmetric) were eliminated from our analyses due to erroneous upper body joint angles.*

**Supplementary Table Ⅶ.** The mean absolute error (MAE) and standard deviation (std) over stance phase and at each stance-phase peak of ground reaction force in percent bodyweights (%bodyweights) and knee adduction moment (%bodyweights*height) for each gait pattern, including natural walking and six different gait modifications.

| Gait pattern (# of trials) | Ground reaction force | | | Knee adduction moment | | |
|---|---|---|---|---|---|---|
| | **Peak 1 MAE (std) (%BW)** | **Peak 2 MAE (std) (%BW)** | **Stance phase MAE (std) (%BW)** | **Peak 1 MAE (std) (%BW*Ht)** | **Peak 2 MAE (std) (%BW*Ht)** | **Stance phase MAE (std) (%BW*Ht)** |
| **Natural (14)** | 2.7 (2.0) | 6.1 (4.6) | 7.9 (1.5) | 0.52 (0.32) | 1.17 (0.57) | 0.67 (0.16) |
| **Bouncy (16)** | 3.6 (2.6) | 7.9 (4.3) | 8.5 (2.5) | 0.93 (0.55) | 1.56 (0.65) | 0.94 (0.36) |
| **Crouch (15)** | 2.8 (2.2) | 6.6 (3.7) | 7.3 (1.7) | 0.94 (0.67) | 0.98 (0.71) | 0.77 (0.25) |
| **Forefoot strike (15)** | 2.5 (2.1) | 6.2 (3.8) | 7.6 (2.1) | 0.70 (0.45) | 1.17 (0.67) | 0.80 (0.22) |
| **Medial thrust (13)** | 3.7 (3.2) | 7.6 (4.4) | 8.2 (0.8) | 0.96 (0.87) | 1.20 (0.49) | 0.86 (0.35) |
| **Smooth (7)** | 1.4 (0.6) | 3.4 (1.8) | 7.3 (1.7) | 0.55 (0.27) | 1.41 (0.51) | 0.76 (0.15) |
| **Trunk sway (4)** | 2.5 (1.2) | 3.2 (2.8) | 8.5 (1.2) | 0.26 (0.12) | 0.10 (0.03) | 0.44 (0.07) |
| **Overall (84)** | **2.9 (2.4)** | **6.4 (4.2)** | **7.9 (1.9)** | **0.76 (0.60)** | **1.19 (0.68)** | **0.79 (0.29)** |

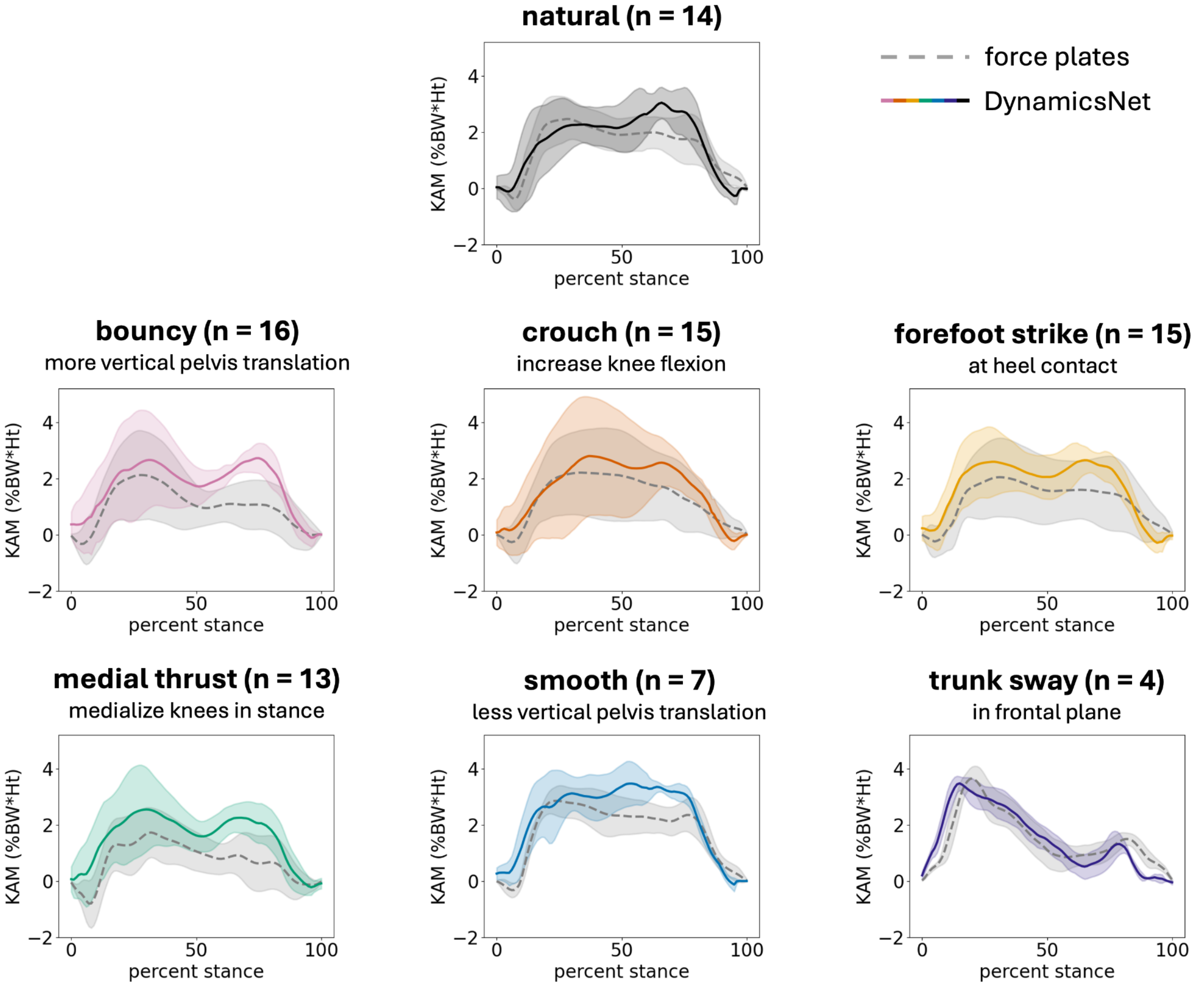


**Supplementary Figure 3.** Mean ± standard deviation (shaded) knee adduction moment (KAM) in units of percent bodyweights times height (%BW*Ht) for DynamicsNet model estimates (solid line) and force plate measurements (dotted gray line) over stance phase for an unseen dataset of optical motion capture-based kinematics of natural walking (top) and six different gait modifications (bottom two rows) from three participants in the 3rd, 4th, and 6th “Grand Challenge” competitions [2], [3]. KAM was calculated as the cross product between the lever arm (defined from the knee joint center to the DynamicsNet-estimated center of pressure) and the DynamicsNet-estimated ground reaction force.

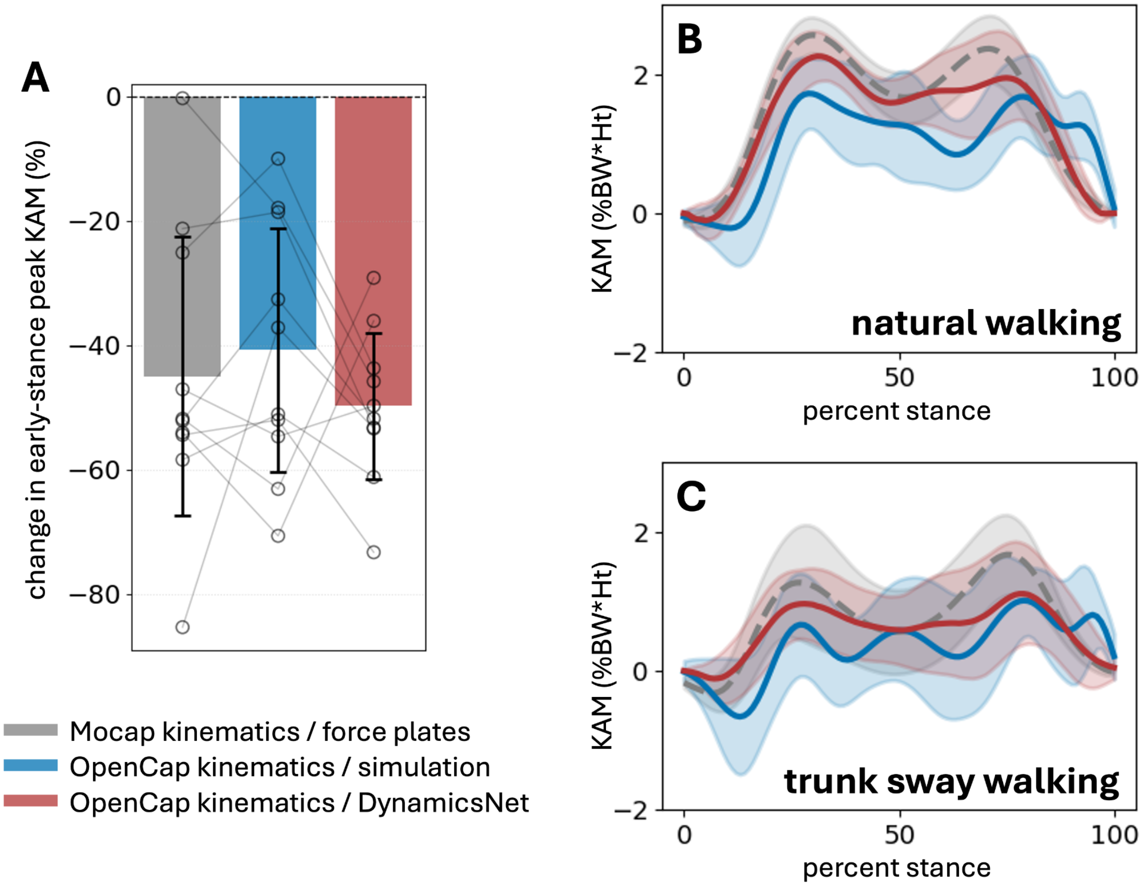


**Supplementary Figure 4. Comparison between gold-standard motion capture, OpenCap, and DynamicsNet for detecting differences in knee loading during walking. (A)** The percent change in early-stance peak knee adduction moment (KAM) for each measurement method, averaged over all trials and participants. Each marker represents the average change over trunk sway walking trials for each participant, and a line connects the participant’s values across the three methods. **(A)** The mean ± standard deviation (shaded) KAM over stance phase for natural walking and **(B)** walking with a trunk sway gait modification across ten participants in the OpenCap validation dataset [4], calculated from motion capture-based kinematics and force plate measurements (dotted, gray), OpenCap-based kinematics and musculoskeletal simulation for ground reaction force estimates (solid, blue), and OpenCap-based kinematics and DynamicsNet for ground reaction force estimates (solid, red).

**Supplementary Table Ⅷ.** Mean absolute errors of DynamicsNet (without using activity imbalance weighting during training) for predicting ground reaction force (GRF) in percent bodyweights (BW), center of pressure (CoP), ground reaction moment (GRM), and free torque. Errors are reported for each activity in the test set, including full gait cycles and both contact and flight phases. The vertical component of GRF, GRM, and free torque vectors aligns with the global vertical axis, while the anterior-posterior (ant-post) and mediolateral (med-lat) components align with the pelvis reference frame. CoP is expressed in the calcaneus reference frame, and error was only calculated during ground contact. The 95% confidence interval (CI) is shown for the “Overall” errors, averaged over all activities.

| **Test Set Activity** | **GRF norm (%BW)** | GRF ant-post (%BW) | GRF vertical (%BW) | GRF med-lat (%BW) | **CoP norm (cm)** | CoP ant-post (cm) | CoP med-lat (cm) | **GRM norm (Nm/kg)** | **Free torque norm (Nm/kg)** |
| --- | --- | --- | --- | --- | --- | --- | --- | --- | --- |
| **Walking** | 3.0 | 0.9 | 2.4 | 0.9 | 2.8 | 2.1 | 1.1 | 0.16 | 0.04 |
| **Balance** | 2.3 | 0.9 | 1.5 | 0.9 | 1.3 | 0.9 | 0.7 | 0.11 | 0.02 |
| **Running** | 2.4 | 0.6 | 2.0 | 0.6 | 1.7 | 0.9 | 0.6 | 0.09 | 0.01 |
| **Jump** | 4.9 | 1.2 | 4.3 | 1.1 | 2.6 | 2.0 | 1.0 | 0.16 | 0.03 |
| **Squat / Sit-to-Stand** | 3.5 | 1.3 | 2.2 | 1.6 | 2.4 | 2.0 | 0.7 | 0.20 | 0.04 |
| **Lunge** | 4.5 | 1.7 | 3.6 | 0.9 | 2.5 | 1.2 | 1.0 | 0.18 | 0.04 |
| **Stairs** | 4.0 | 1.0 | 3.6 | 0.7 | 2.7 | 2.0 | 0.9 | 0.09 | 0.03 |
| **Other** | 6.6 | 1.3 | 6.0 | 1.3 | 3.1 | 2.7 | 0.7 | 0.14 | 0.03 |
| **Overall** [95% CI] | **2.9** [2.4, 3.2] | **0.9** [0.8, 1.0] | **2.2** [1.8, 2.6] | **0.9** [0.7, 1.1] | **2.3** [1.6, 3.1] | **1.7** [1.1, 2.5] | **0.9** [0.7, 1.2] | **0.14** [0.10, 0.19] | **0.03** [0.01, 0.06] |

### SUPPLEMENTARY INFORMATION

#### Supplementary Note 1: dataset cleaning and processing.

We performed a series of data cleaning and pruning steps, in addition to manual review of a portion of the data to ensure accurate force plate measurements and inverse kinematics results. We use the term “missing GRF flag”, which is assigned to each frame in the dataset to denote whether the frame contains valid force plate measurements and kinematics, and thus if it is usable data or not.

##### Systematic cleaning and pruning criteria

We adapted the following cleaning criteria from GaitDynamics [5], a model that was also trained on the AddBiomechanics Dataset:

- For each trial, we eliminated frames that had centers of pressure deviations more than 30 cm from the calcaneus. Any trials that had such deviations for more than 1% of the trial’s valid contact phases were dropped.
- We dropped trials that had average trunk rotation angles exceeding 45°. We also added dropping trials with trunk rotation angles that frequently changed between two values (i.e., the torso rapidly “flipping” left and right).
- For frames with any joint angular velocity exceeding $2,000°s^{-1}$, we eliminated this frame as well as the two before and two after.
- We marked trials that had missing GRF flags that changed more than 30 times as “not missing GRF” for the whole trial, since we determined that it is unlikely for GRF to be actually missing in such a frequent pattern for a given trial, and rather was an artifact of processing. This typically occurred for treadmill trials.

We performed the following additional cleaning steps:

- We eliminated treadmill trial segments that had no force plate measurements.
- We masked GRF and centers of pressure with zeros during flight phase.
- For sit-to-stand trials, we eliminated frames with unmeasured seat forces.
- We resampled all data to 100 Hz using linear resampling after incorporating existing manual reviews (see: Supplementary Note 1: dataset cleaning and processing, Manual review), and before performing the center of pressure and kinematic cleaning steps described above.
- Due to the discontinuity in joint angles at the $\pi/-\pi$ boundary, we unwrapped joint angles to make them continuous before resampling, and then wrapped them back to the standard $\pi/-\pi$ ranges after resampling.

***We also made corrections to the original AddBiomechanics Dataset:***

- We corrected the biological sex labels for participants from the Santos *et al.*, 2017 dataset [6], which were incorrectly set to all “male” in the AddBiomechanics Dataset.
- We found that physics-based features calculated on the Moore *et al.*, 2015 dataset [7] had consistent offsets from the force plate measurements, suggesting incorrect participant mass labels. To correct these for each participant, we averaged the total vertical GRF divided by the acceleration due to gravity during each quiet standing trial (from $m=F/g$), and then averaged the calculated masses over all trials. The updated participant masses and more details about this

implementation can be found in our Github code repository at https://github.com/stanfordnmbl/DynamicsNet.

##### Manual review

The AddBiomechanics Dataset was originally reviewed by human raters for accurate force plate measurements and inverse kinematics results. However, due to updates in trial segmentation from the AddBiomechanics software [8] after the dataset’s original curation, some of the original manual reviews did not align with the data for some composing datasets. We retained original reviews if they had the same trial length as the current trial, in addition to other criteria described in our Github code repository at https://github.com/stanfordnmbl/DynamicsNet. For some datasets and trial types which we had high confidence in the data quality, we disregarded existing manual reviews and defaulted all frames to “not missing GRF”. We then applied our systematic cleaning and pruning criteria on these data, which further eliminated some frames and trials. From this initially cleaned data, we also manually re-reviewed 460+ trials that would have been otherwise discarded from the final dataset, to recover additional usable data and incorporate more underrepresented activity types, including overground walking. Further dataset-specific details about inclusion and exclusion criteria, cleaning criteria, and manual reviews are described in our Github code repository.

Every frame in our final dataset is marked as usable or unusable based on the manual reviews and cleaning criteria, which we used for constructing model training and evaluation windows. Note that Table Ⅱ includes statistics from data from our curated dataset that is valid for model training and evaluation (i.e., contiguous 50 frames with all “not missing GRF” frames, etc.), rather than the statistics for all of the curated dataset.

##### Activity type classification

To classify each trial’s activity type, we adopted the activity labels from the AddBiomechanics Dataset; for any missing labels, we inferred the activity type from the trial name or visualized the motion to manually assign a label. While the activity labels were not provided with the original AddBiomechanics Dataset, we provide our activity labels with our curated dataset at https://janellekaneda.github.io/DynamicsNet-project-page/.

#### Supplementary Note 2: computing DynamicsNet features.

We omitted the pelvis translational and rotational kinematics as model inputs, to avoid fitting to certain moving directions. Additionally, the lack of anterior translation in treadmill gait trials would result in velocity-based features having smaller magnitudes than overground gait trials. To ensure all input features had similar distributions for a given activity type, for treadmill trials, we adjusted the pelvis and center of pressure anterior-posterior translation. We estimated treadmill speed by finite differencing the anterior-posterior position of the calcaneus when vertical GRF was greater than 40 %BW; we used the median speed over each of these stance regions, and interpolated the speed between stance phases [5]. During walking double-support, we averaged the median speed calculated from each leg. We then adjusted the anterior-posterior translation by adding the displacement from the estimated treadmill speeds before computing all input features.

To mitigate noise from double differentiation of acceleration-based input features, we used a 4th-order Butterworth lowpass filter with zero internal filter-state initialization on the pelvis linear and angular acceleration, whole-body center of mass acceleration, and the zero moment point features using activity-specific cutoff frequencies (Hz): walking = 6, running = 15, squat = 5, sit-to-stand = 5, stairs = 6, jump = 30, lunge = 5, standing = 3, other = 15.

#### Supplementary Note 3: model architecture and training details.

##### DynamicsNet LSTM

To collapse the node dimension of the ST-GCN embeddings as input to the LSTM, we first constructed trainable importance parameters for each node and applied a softmax activation to obtain normalized node-importance weights, $w_n$. Then, we constructed a node-weighted average over all ST-GCN node features by applying the node-importance weights to the output of the last ST-GCN layer, $x_{\text{GNN}}$ and summing over the nodes $N$ (1):

$$h_{\text{global}}[B, T, H] = \sum_{n=1}^{N} w_n \, x_{\text{GNN}}[B, T, N, H] \quad (1)$$

where $B$ is the batch size, $T$ is the time dimension, and $H$ is the features dimension. We then input the $h_{\text{global}}$ vector into the LSTM. We broadcast the LSTM outputs back to the node dimension before concatenation with the last-layer ST-GCN embeddings.

##### Center of pressure constraint

We passed the CoP output features through *tanh* activation, and then applied scale factors of 12.5 cm in the anterior-posterior direction, 5 cm in the mediolateral direction, and 10 cm in the superior-inferior direction. We then offset the CoP predictions by an additional 12.5 cm in the anterior direction, since the calcaneus reference frame origin is located posteriorly.

##### Model training

A window of the curated AddBiomechanics Dataset was valid for training if all frames within the window were marked as usable from our prior data cleaning criteria. When constructing windows from each trial segment, we excluded the first and last frames since there were no GRF measurements on these frames due to the segmentation processing method in AddBiomechanics [8]. We also excluded the second to last frame during model training on both the training and development sets, as we found this improved model performance. We constructed development set samples using the same sliding window scheme as the training data, and also calculated the total loss on the development set after each epoch. For the curated AddBiomechanics Dataset test set, we only excluded the first and last frame for evaluation.

We performed over 600 model training experiments during DynamicsNet’s development. Early experiments included evaluating different core architectures and sizes; training optimization parameters; various joint kinematic, body kinematic, and physics-based input feature combinations; output feature formulation; physics-based loss terms; and activity-type balancing methods. Once DynamicsNet’s current core architecture (graph convolutional network) was solidified, additional experiments included various hyperparameter tuning and evaluating model components, such as model size, loss term weights, early stopping criteria, and LSTM module formulation. Iterative data cleaning and processing (see

Supplementary Note 1: dataset cleaning and processing) were conducted simultaneously to model development and informed the development process. More details about model training experiments are included in our Github code repository at https://github.com/stanfordnmbl/DynamicsNet.

The final DynamicsNet model trained for the maximum of 72 hours; the best epoch (i.e., the epoch with the lowest development set loss) was 17.

#### Supplementary Note 4: programming and hardware details.

We implemented DynamicsNet and model training in Python 3.9 and PyTorch 2.1, compiled with CUDA 12.1. We used a NVIDIA A40 GPU for model training on the Stanford Sherlock High-Performance Computing cluster (RRID:SCR_026161). We also used the Sherlock cluster GPU for running inference and calculating error metrics on the test set for the main DynamicsNet model, the cross validation models, the baseline comparison models, and the activity imbalance ablation model. We performed the case study evaluations on a personal laptop (Macbook Pro, Apple M1 Pro chip, 10-core CPU, 32 GB unified memory).

#### Supplementary Note 5: evaluation details.

We used a batch size of 512 for all evaluations on the curated AddBiomechanics Dataset test set (Table Ⅱ).

##### Vector transformation for error calculations

To construct a rotation matrix ${}^{Y}\mathbf{R}_{G}$ that transforms GRF predictions from the global reference frame ($G$) to a “yaw-only” pelvis reference frame ($Y$), we first projected the pelvis anterior-posterior axis onto the world ground plane to create the forward component $\hat{\mathbf{f}}$ (2):

$$\hat{\mathbf{f}} = \frac{[f_x,\, 0,\, f_z]^{\mathsf{T}}}{\|[f_x,\, 0,\, f_z]\|_2} \quad (2)$$

Then, the mediolateral component was the cross product between the forward component and the global vertical component $\mathbf{e}_y$ (3):

$$ {}^{Y}\mathbf{R}_{G} = \begin{bmatrix} \hat{\mathbf{f}}^{\mathsf{T}} \\ \mathbf{e}_y^{\mathsf{T}} \\ (\hat{\mathbf{f}} \times \mathbf{e}_y)^{\mathsf{T}} \end{bmatrix} \quad (3)$$

Finally, we rotated GRF predictions from the pelvis reference frame ($P$) to the yaw-only reference frame (${}^{Y}\mathbf{R}_{P}$) by using the global-to-pelvis frame rotation matrix ${}^{P}\mathbf{R}_{G}$ (4):

$$ {}^{Y}\mathbf{R}_{P} = {}^{Y}\mathbf{R}_{G} \left({}^{P}\mathbf{R}_{G}\right)^{\mathsf{T}} \quad (4)$$

#### Contact phase-only evaluations

For jump landings, we defined the contact phase from foot strike to fully standing. For squats, we defined the contact phase as the period from full standing, performing a squat, to reaching full standing again. We calculated Euclidean norm errors for GRF, as well as mean absolute errors for peak GRF magnitude and anterior-posterior and mediolateral CoP in the calcaneus reference frame. We also calculated the GRF Euclidean norm errors relative to the force plate peak GRF over each contact phase, since activities with higher forces such as jumping may have higher error magnitudes.

#### Comparison models

We implemented these models using the same input features as DynamicsNet (except for the physics-based features), as well as the same output features, predicted on the last frame of the input window. We eliminated constraining CoP, predicting contact classification, and using activity imbalance weighting during training. We trained with the same dataset, loss function and loss term weights, optimizer, batch size, learning rate, and early stopping criteria.

We used hidden sizes that resulted in total model sizes that were comparable to DynamicsNet: [256, 256] for the LSTM; [512, 256] for the MLP; and [64, 128, 256, 256] for the TCN. The comparison ST-GCN had identical parameters to DynamicsNet, except we omitted the LSTM module and did not use adaptive edge weights. For adapting GroundLinkNet [9], we built upon our previous adaptation of the model in [10]. While we retained GroundLinkNet’s core convolutional neural network architecture, we changed the input and output features to match our other comparison models, and added an additional fully connected layer to account for more output features. We provide the command lines for reproducing each of these trained models in our Github code repository https://github.com/stanfordnmbl/DynamicsNet.

#### Case Study details

##### *Case Study 1: detecting loading asymmetries during squats and drop jumps from OpenCap video*

We tested DynamicsNet on natural and asymmetric squats and drop jump landings from the OpenCap in-lab validation dataset [4] originally processed in OpenSim, which was unseen data to the model. Ten participants performed three repetitions of each activity naturally, and three repetitions asymmetrically with less force under the left foot. We compared DynamicsNet to the musculoskeletal simulation method used in OpenCap [11] as well as to results using gold-standard optical motion capture and force plates [4].

To best replicate the OpenCap evaluations, we lowpass filtered DynamicsNet predictions using the same settings as the force plate filtering in [4], with cutoffs of 4 Hz for squats and 30 Hz for drop jumps. To account for the additional noise from video-based kinematics, we filtered DynamicsNet’s acceleration based features with lower cutoffs: 3 Hz for squats and 15 Hz for drop jumps. We also eliminated the following trials due to erroneous large deviations and discontinuities in the upper body joint angles from the provided kinematics, which caused erroneous input features for DynamicsNet: Subject 4, trial DJAsym1; and Subject 5, trial DJ1.

We adopted the inter-limb asymmetry classification case study from [4]. However, instead of using muscle activation for the symmetry index, we used peak knee flexion moments for squats (as used in the field study from [4]), and peak GRF magnitude for drop jumps. To calculate knee flexion moments from DynamicsNet, we used the model’s predictions of GRF, CoP, and free torque in OpenSim’s Inverse Dynamics Tool. We used the lowpass filtering cutoffs for the kinematics in [4] to filter the coordinates input into the Inverse Dynamics Tool, with 4 Hz for squats and 30 Hz for drop jumps. For joint moments from video/simulation and motion capture/force plates, we used the inverse dynamics results provided with the OpenCap validation dataset.

For each method (DynamicsNet, simulation, and gold-standard), we averaged the symmetry indices from all squat repetitions and drop jump trials for each participant and instructed condition (natural and asymmetric). However, instead of using the instructed condition as the ground-truth labels of natural or asymmetric, we labeled trials that had repetition-averaged symmetry indices calculated from gold-standard measurements that were greater than or equal to 1.10 [1] as asymmetric. This resulted in some instructed “natural” trials to be labeled as asymmetric, and vice versa. To maximize classification accuracy for the estimation methods (DynamicsNet and simulation), we used the threshold that optimized the Youden’s index (sensitivity + specificity - 1) for each method. We then compared the classification accuracies and areas under the receiver operator characteristic curve.

For both natural and asymmetric conditions for each activity and metric (knee flexion moment for squats and GRF for drop jumps), we also computed the Euclidean norm error over the region of interest (drop jump landings and squat repetitions), as well as the mean absolute error of the peak values.

##### *Case Study 2: estimating external loading during knee osteoarthritis gait modifications*

We tested DynamicsNet on an unseen dataset of optical motion capture and force plate measurements for natural walking and six different gait modifications performed by individuals with total knee replacements from the 3rd, 4th, and 6th “Grand Challenge” competition datasets [2], [3], processed with AddBiomechanics as part of the original AddBiomechanics Dataset [10]. For each trial, we used the GRF and CoP from the leg with the instrumented knee replacement, and selected the longest stance phase for analysis, in order to mitigate inclusion of incomplete stance phases. We evaluated predictions for GRF and knee adduction moment (KAM), calculated as the frontal ($x$) component of the cross product between GRF and the lever arm from the knee joint center ($\mathbf{r}_{\text{knee}}$) to the CoP ($\mathbf{r}_{\text{CoP}}$) (5) [5], [12], using DynamicsNet GRF predictions and optical motion capture kinematics. For gold-standard comparisons, we calculated KAM using the same method, using force plate measurements instead of DynamicsNet GRF predictions.

$$KAM = \left[(\mathbf{r}_{\text{CoP}} - \mathbf{r}_{\text{knee}}) \times \mathbf{GRF}\right]_x, \qquad \mathbf{r}_{\text{CoP}} = \begin{bmatrix} x_{\text{CoP}} & 0 & z_{\text{CoP}} \end{bmatrix}^T \quad (5)$$

We calculated Pearson’s linear and Spearman’s rho rank correlations between DynamicsNet and gold-standard measurements for estimating the peak GRF during the first 50% of stance (“early-stance”), over all trials for natural walking and gait modifications. We also calculated the correlations for *changes* in early-stance peak GRF induced by gait modifications, computed by subtracting the average peak GRF from the participant’s natural trials from the peak GRF from each of their gait modification trials [13]. We defined strong correlations as 0.70 and above [14]. To assess overall performance, we calculated the Euclidean norm error over stance phase and the mean absolute error for early- and late-stance peaks for GRF and KAM.

In this case study, we also tested the OpenCap validation dataset [4], evaluating how well DynamicsNet and simulation could estimate the average percent change in early-stance peak KAM induced by trunk sway walking compared to natural walking from video-based kinematics. As in Case

Study 1, we filtered acceleration-based input features with a 3 Hz cutoff, and DynamicsNet predictions with a 6 Hz cutoff. For each method (DynamicsNet, simulation, and gold-standard) and each participant’s trunk sway trial, we calculated the percent change in peak KAM ($\%\Delta KAM_{peak}$) (6), where $KAM_{peak, trunksway}$ is the peak KAM of the trunk sway trial and $\overline{KAM}_{peak, natural}$ is the average peak KAM of the participant’s natural trials. We calculated KAM for each method using (5). We compared DynamicsNet’s estimates of percent change to musculoskeletal simulation estimates and gold-standard optical motion capture and force plate measurements. For both natural and trunk sway trials, we also calculated mean absolute errors for KAM over stance phase for DynamicsNet and simulation against gold-standard measurements.

$$\%\Delta KAM_{peak} = \frac{KAM_{peak,\text{trunksway}} - \overline{KAM}_{peak,\text{natural}}}{\overline{KAM}_{peak,\text{natural}}} \times 100 \quad (6)$$

##### *Case Study 3: detecting differences in center of pressure during postural sway*

For participants S7, S11, S13, S22, and S48 from the Santos *et al.*, 2017 dataset [6] in the held-out test set from the curated AddBiomechanics Dataset, we analyzed all three postural sway trials for each participant from the closed eyes on a rigid surface condition. Due to the trial segmentation processing method in AddBiomechanics [8], each minute-long trial was separated into three 20-second segments, and we omitted the first and last frame of each segment since there were no GRF measurements for these frames. We concatenated the trimmed segments together to calculate the area of the net CoP 95% prediction ellipse [6], a metric used to quantify postural sway [15], [16], for each trial. We compared the average net CoP area over all trials for each participant estimated from DynamicsNet vs. force plate measurements. We also calculated the mean absolute error for DynamicsNet’s estimates of net CoP area against force plate measurements over all trials and participants.

#### Comparing kinematics from video vs. optical motion capture in the OpenCap validation dataset

We compared DynamicsNet’s predictions using kinematics from video vs. optical motion capture for drop jumps, walking, squats, and their asymmetric conditions in the OpenCap validation dataset [4]. We also compared DynamicsNet’s predictions to OpenCap’s current dynamics estimation method, musculoskeletal simulation, which were provided with the dataset. We replicated the mean absolute error computations for GRF and joint moments from Table 1 in [4]. We also reported the mean errors over all three activities and their asymmetric conditions.
